# The Golgi-endosomal trafficking protein MON-2 regulates extracellular vesicle release to maintain neuronal morphology

**DOI:** 10.64898/2026.12.03.770690

**Authors:** Seungmee Park, Yixiao Xiao, Ting Zhao, Bianca L. Guerra, Alissa Rumin, Ann M. Wehman, Yishi Jin, Andrew D. Chisholm

## Abstract

Mature neurons have largely stable, resilient morphologies. The mechanistic basis of neuronal resilience is important for understanding aging and neurodegenerative conditions. Using unbiased genetic screening in *C. elegans*, we uncover a role for the conserved protein MON-2 in maintaining stable neuron morphology. MON-2 proteins function in Golgi-endosome trafficking and are implicated in longevity. We identified MON-2 gain of function (*gf*) mutations affecting the Homology Downstream of Sec7 (HDS) domain. We show that *mon-2(gf)* suppresses neuron morphology defects due to loss of function in *sax-2*/Fry, whereas loss of function in *mon-2* enhances neuronal morphology maintenance defects of *sax-2* mutants. Tissue-specific rescue and protein depletion experiments indicate MON-2 acts cell-autonomously in neurons and is continuously required in adults. Wild type MON-2 co-localizes with Golgi and endosomal vesicles, whereas MON-2(*gf*) forms stabilized clusters and displays increased association with the plasma membrane. We show that MON-2(*gf*) suppresses extracellular vesicle release in multiple cell types and drives plasma membrane phosphatidylethanolamine asymmetry. Our results reveal MON-2-dependent regulation of lipid asymmetry and EV release as a key control point in the stabilization of neuronal morphology.

**Highlights:**

- Golgi- and endosome-associated MON-2 regulates maintenance of neuronal morphology
- MON-2 functions cell-autonomously and continuously throughout adulthood
- MON-2 regulates phospholipid asymmetry, and MON-2 gain-of-function suppresses extracellular vesicle release
- MON-2 modulates the subcellular pattern of the endosomal regulator PAD-1

## Introduction

In mature nervous systems, neurons maintain their overall morphology for the life of organisms (Benard and Hobert, 2009). Neuronal resilience decreases with both molecular and cellular insults and stress accumulating with age (Kampmann, 2024; Traxler et al., 2023). These cumulative effects can manifest as neurological diseases and disorders. Although extensive research has identified factors involved in neuronal development, relatively less is known about how neurons maintain their morphology with age.

Genetic studies in model organisms have identified factors critical to post-developmental maintenance of neuronal morphology, including the ECM and secreted proteins (Desse et al., 2021; Zhou and Chen, 2011) and the cytoskeleton (Okenve-Ramos et al., 2024). A key neuronal maintenance pathway discovered in *C. elegans* involves the scaffold SAX-2/Fry, its associated kinase SAX-1/Ndr (Gallegos and Bargmann, 2004), and the lipid metabolism regulator DIP-2/Dip2 (Noblett et al., 2019). These protein families are implicated in human neurological disease (Ma et al., 2019; Pan et al., 2024), however their cellular functions have remained elusive. By exploiting *dip-2 sax-2* double mutants as a sensitized background to uncover factors critical for the maintenance of neuronal morphology, we previously identified altered function of *pad-1*/Dopey and *tat-5*/P4B-ATPase as suppressors of *dip-2 sax-2* neuronal maintenance defects (Park et al., 2024). These findings revealed PE asymmetry and EV release as potential determinants of neuronal morphology maintenance. However, the mechanisms by which neurons regulate PAD-1 and/or TAT-5 lipid flippase activity remain poorly understood.

Dopey and P4B-ATPase proteins interact with several other proteins including the MON2 (<u>Mon</u>ensin sensitive) protein family. MON2 proteins were initially identified in screens for factors involved in intracellular trafficking. Yeast *mon2* loss-of-function mutants are viable and are synthetically lethal with other mutants affecting Golgi to endosome transport (Singer-Kruger and Ferro-Novick, 1997). Yeast *mon2* mutants are sensitive to monensin, an antibiotic that preferentially disrupts Golgi trafficking (Muren et al., 2001). These findings suggest that in yeast MON2 becomes essential upon disruption of intracellular trafficking. Mon2 family proteins share multiple conserved domains with Arf guanine nucleotide exchange factors (GEFs) of the GBF/Gea and BIG/Sec7 families (Bui et al., 2009; Mouratou et al., 2005). MON2 proteins are predicted to have an extended alpha-solenoid structure similar to Sec7 but lack GEF catalytic domains and are hypothesized to act as scaffolds (Gillingham et al., 2006).

From yeast to mammals, MON2 proteins localize to the Golgi and to various endosomal compartments (Mahajan et al., 2019). MON2 is involved in separation of recycling endosomes from early endosomes in cargo trafficking and in retrograde or bidirectional trafficking between the Golgi and endosomal compartments (Efe et al., 2005; Zhao et al., 2020). MON2’s roles in membrane trafficking involve interactions with various partners. For instance, mammalian MON2 maintains peripheral organelle positioning by indirectly associating with kinesin-1 through Dopey (Mahajan et al., 2019). Furthermore, MON2 localization to Golgi is mediated by binding specific lipids such as phosphatidic acid (PA) (Mahajan et al., 2019). In *C. elegans* loss of *mon-2, pad-1*, or *tat-5* function suppresses trafficking defects of phospholipid metabolism mutants (Kanamori et al., 2008). Loss of *pad-1* or *tat-5* function results in externalization of PE and concomitant elevation of extracellular vesicle (EV) release, resulting in lethality (Wehman et al., 2011). In contrast, EV overproduction only becomes obvious in *mon-2* mutants when other trafficking regulators are also disrupted (Beer et al., 2018) and *mon-2* disruption has no overall effect on viability. *C. elegans* MON-2 has instead been implicated in autophagy-dependent longevity (Jung et al., 2021) and in an endosomal recycling pathway important for systemic RNAi (Yoshida et al., 2023). In the context of endosomal sorting of Wntless in human cells, MON2 may function independent of DOPEY (McGough et al., 2018). Overall, MON2 proteins appear to act in several cellular processes, either in concert with Dopey and P4B-ATPases or independently. While prior studies have focused on MON-2 function in non-neuronal cells, the role of this pathway in neuronal biology has remained unknown.

The highly aberrant neuronal architecture of *dip-2 sax-2* double mutants has allowed efficient isolation of suppressors that restore normal neuronal morphology. Here we show that *mon-2(gf)* restores neuronal morphology in *dip-2(0) sax-2(0)* mutants. *mon-2(gf)* also suppresses EV release from neurons and embryonic cells in multiple backgrounds. *dip-2(0) sax-2(0)* mutants display aberrant loss of PE asymmetry, which is restored by *mon-2(gf)* mutations. Our results establish MON-2 as a key regulator of neuronal morphology maintenance.

## Results

### Altering MON-2 function restores normal neuronal morphology in *sax-2* mutants

In a forward genetic screen for suppressors of *dip-2(0) sax-2(0)* double mutants (“0” denotes null), we isolated two mutations that restored body size, reproduction and touch receptor neuron (TRN) morphology (Figure 1A and Figure S1A, B). By whole genome sequencing and verification via outcrossing (see Methods), we identified these as causing missense alterations in *mon-2* (Figure 1B). The allele *ju2070* alters proline 689 to serine (P689S), and *ju2063* alters glycine 693 to arginine (G693R). Both residues are located between the HDS1 (<u>H</u>omology <u>D</u>ownstream of <u>S</u>ec7) and HDS2 domains and are conserved in animal MON2 orthologs (Figure 1C). In an AlphaFold prediction of *C. elegans* MON-2 structure, P689 and G693 residues lie within a loop between the end of HDS1 and beginning of HDS2 (Figure 1C and 1D). Notably, an equivalent region between HDS1 and HDS2 in yeast Sec7 also contains a disordered region, the H-loop, which is critical for membrane binding and Sec7 localization to Golgi (Brownfield et al., 2024).

**Figure 1.**
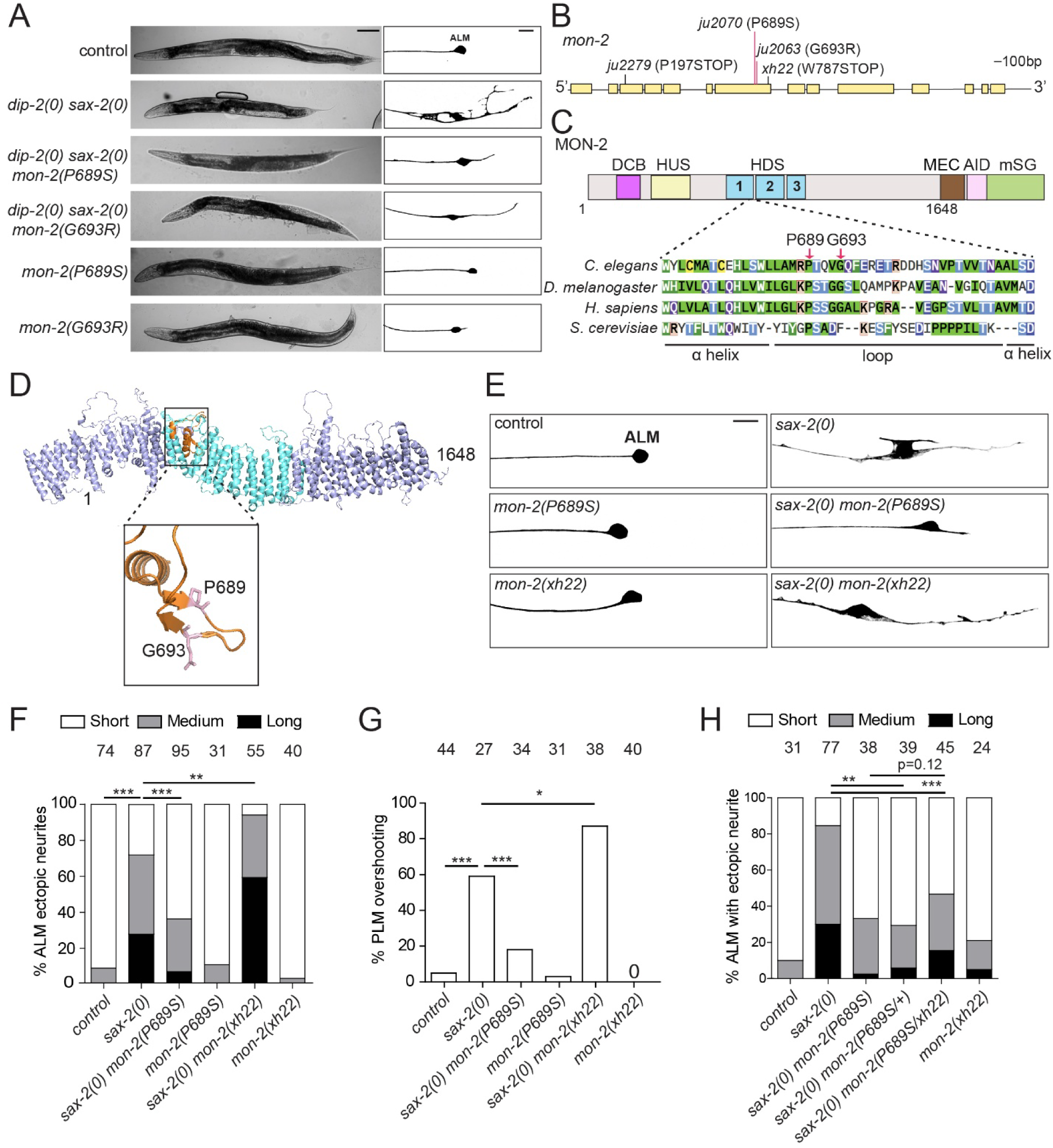
Gain of function in *mon-2* suppresses defects in neuronal morphology. (A) Images of body and ALM morphology of 1-day old adults. Scales = 100 µm (for body images) and 10 µm (for neuronal images). (B) The structure of *mon-2* gene annotated with loss-of-function mutations (*ju2279*, *ju2298*, and *xh22*) in black lines and the two suppressor mutations (*ju2063* and *ju2070*) in red lines. (C) *Top*, the structure of MON-2 protein. Domains in pink, yellow, and blue are conserved among MON2 and SEC7 proteins: DCB (Dimerization and Cyclophilin Binding), HUS (Homology Upstream of Sec7), and HDS (Homology Downstream of Sec7). The MEC (Mon2 extreme C-terminal region) domain is specific to the MON2 family. HDS is divided into HDS1, HDS2, and HDS3, separated by less-conserved regions predicted to form disordered loops. Auxin-induced degradation (AID) and mStaygold (mSG) sequences were inserted at the stop codon of *mon-2*. *Bottom*, sequence alignment of the MON2 region spanning from the end of HDS1 to the region between HDS1 and HDS2. In HDS1, the two highly conserved residues P689 and G693 were altered by *ju2070* and *ju2063*, respectively. (D) AlphaFold-predicted structure of *C. elegans* MON-2. The HDS domain is colored in cyan. The region corresponding to the sequence alignment in (C) is colored in orange. Inset, magnified view of the sequence alignment region highlighting the two residues altered by the suppressor mutations. (E) Images of ALM morphology. Scale = 10 µm. (F) Quantitation of ALM ectopic neurite length: short (0-10 µm), medium (10-30 µm), and long (>30 µm). Numbers above bars represent the number of ALMs scored in each genotype. Fisher’s exact test on the long-neurite fraction: \*\**p*<0.01 and \*\*\**p*<0.001. (G) Quantitation of PLM axon overshooting, defined as PLM axons extending anterior to ALM soma. Numbers above bars represent number of PLMs scored in each genotype. 0 above the tick in x-axis represents a zero value. Fisher’s exact test: \**p*<0.05 and \*\*\**p*<0.001. (H) Quantitation of ALMs with ectopic neurites in males. + indicates the wild-type copy of *mon-2*. Numbers above bars represent the number of ALMs scored in each genotype. \*\**p*<0.01 and \*\*\**p*<0.001. Fisher’s exact test on the combination of medium- and long-neurite fractions.

To determine the specificity in genetic suppression of *dip-2(0) sax-2(0)* by these *mon-2* mutations, we constructed pair-wise double mutants (Table S1) and examined TRN morphology. Neither *mon-2(P689S)* nor *mon-2(G689R)* significantly suppressed or enhanced *dip-2(0)* ALM neurite morphology (Figure S1C). In contrast, both mutations significantly suppressed ALM morphological defects of *sax-2(0)* mutant adults, including ectopic neurite growth, misshapen soma, axon overshooting, and axonal branching and blebs (Figure 1E, F, G and Figure S1D). This analysis indicates that these *mon-*2 mutations specifically suppress *sax-2(0),* similar to gain-of-function mutation in *pad-1* (Park et al., 2024). *ju2070*[P689S] caused slightly stronger suppression than did *ju2063*[G693R] (Figure S1B, C). We therefore focused on *mon-2(P689S)* in subsequent analyses and confirmed the suppression effect using an independent allele, *ju2222*[P689S], generated by genome editing (Figure 1F and 1G). Together, these results uncover a role for MON-2 in neuronal morphology.

### Loss of function in *mon-2* enhances neuronal morphology defects of *sax-2(0)*

We next asked whether *mon-2(P689S)* confers gain or loss of MON-2 function by comparing phenotypes with loss-of-function (*lf*) alleles. *mon-2(P689S)* single mutants exhibited normal ALM morphology during larval development and at 1-3-day old adult stages. Adult *mon-2(P689S)* mutants were slightly shorter in body length (Figure 1A, E and Figure S1A) and lower in fertility compared to controls (Figure S1B). A previously reported premature stop codon allele *mon-2(xh22*[W787amber]) that behaved similar to *mon-2* RNAi knockdown (Kanamori et al., 2008) (Figure 1B), also did not confer notable defects in ALM neuronal morphology. *mon-2(xh22)* mutants exhibited reduced fertility but were otherwise normal in body shape (Figure 1E, F and Figure S1B). However, in contrast to *mon-2(P689S)*, *mon-2(xh22)* exacerbated ALM neuronal morphology defects in *sax-2(0)* (Figure 1E, 1F, and 1G). Moreover, *sax-2(0) mon-2(xh22)* double mutants exhibited severe larval lethality, egg-laying defects, and reduced fertility, compared to *sax-2(0)* or *mon-2(xh22)* single mutants (Figure S1B). In contrast, *dip-2(0) mon-2(xh22)* double mutants did not significantly suppress or enhance defects in TRN morphology compared to *dip-2(0)* mutants (Figure S1C), consistent with the conclusion that *sax-2(0)* is specifically sensitized to *mon-2* function.

As the stop codon in *xh22* is after the loop with the P689 and G693 mutations, we further verified the effect of *mon-2(lf)* by generating another nonsense allele, *mon-2(ju2279),* which causes P197ochre (Figure 1B). *mon-2(ju2279)* single mutants were normal in body shape and ALM morphology and displayed reduced fertility similar to *mon-2(xh22)* (Figure S1B, E). Like *mon-2(xh22), mon-2(ju2279)* strongly enhanced *sax-2(0)* phenotypes (Figure S1E). These results suggest that the premature stop codons in *xh22* and *ju2279* cause similar loss of MON-2 function and enhance defects in *sax-2(0)* mutants.

Depletion of MON-2 by RNAi knockdown or the *xh22* mutant leads to enlarged multivesicular bodies (MVBs) in embryos (Beer et al., 2018). To determine whether *mon-2(P689S)* affects MVB morphology, we performed transmission electron microscopy. Both the diameter of MVBs and the number of intraluminal vesicles (ILVs) in *mon-2(P689S)* mutants were similar to controls (Figure S1F, G). Thus, the *mon-2(P689S)* allele lacks the embryonic MVB phenotype typical of MON-2 loss-of-function.

As a further test of the genetic nature of P689S, we constructed *sax-2(0)* mutant males heterozygous for *mon-2(P689S)/+* or trans-heterozygous for *mon-2(0)/mon-2(P689S)*. In both genotypes we observed significant suppression of ALM ectopic neurite outgrowth in adults, consistent with a semidominant effect of *mon-2(P689S)* (Figure 1H). Collectively, these data suggest *mon-2* and *sax-2* act in parallel to regulate neuronal morphology, and that *mon-2(P689S)* behaves as a gain-of-function mutation.

### MON-2 functions cell-autonomously and is required continuously to maintain mature neuronal morphology

We next examined the cellular basis of MON-2 function in neuronal morphology maintenance. We visualized the expression of endogenous MON-2 by knocking-in monomeric StayGold(E138D) (henceforth mSG) (Ando et al., 2024) at the C-terminus (Figure 1C). MON-2::mSG animals had normal body morphology and fertility and did not exacerbate *sax-2(0)* TRN morphological defects (Figure S2A), indicating that the tag did not impair MON-2 function. MON-2::mSG fluorescence was detected in many tissues, including neurons, epidermis, and germline (Figure S2B), consistent with previous observations of *mon-2::GFP* transgenes (Beer et al., 2018). In the ALM soma, MON-2::mSG concentrated in two regions flanking the nucleus, surrounded by fainter diffuse signals (Figure 2A), resembling Golgi and endosomal markers (Ailion et al., 2014). In the epidermis near ALM, MON-2::mSG formed numerous small puncta (Figure S2B). In oocytes, MON-2::mSG mainly labeled larger granules, defined by their internal lumen (Figure S2B). Overall, MON-2 appears to reside in a variety of organelles whose appearance varies depending on cell type. Loss of function in *sax-2* did not have a major effect on MON-2::mSG localization (Figure S2B,C, D), consistent with them acting in parallel pathways.

**Figure 2.**
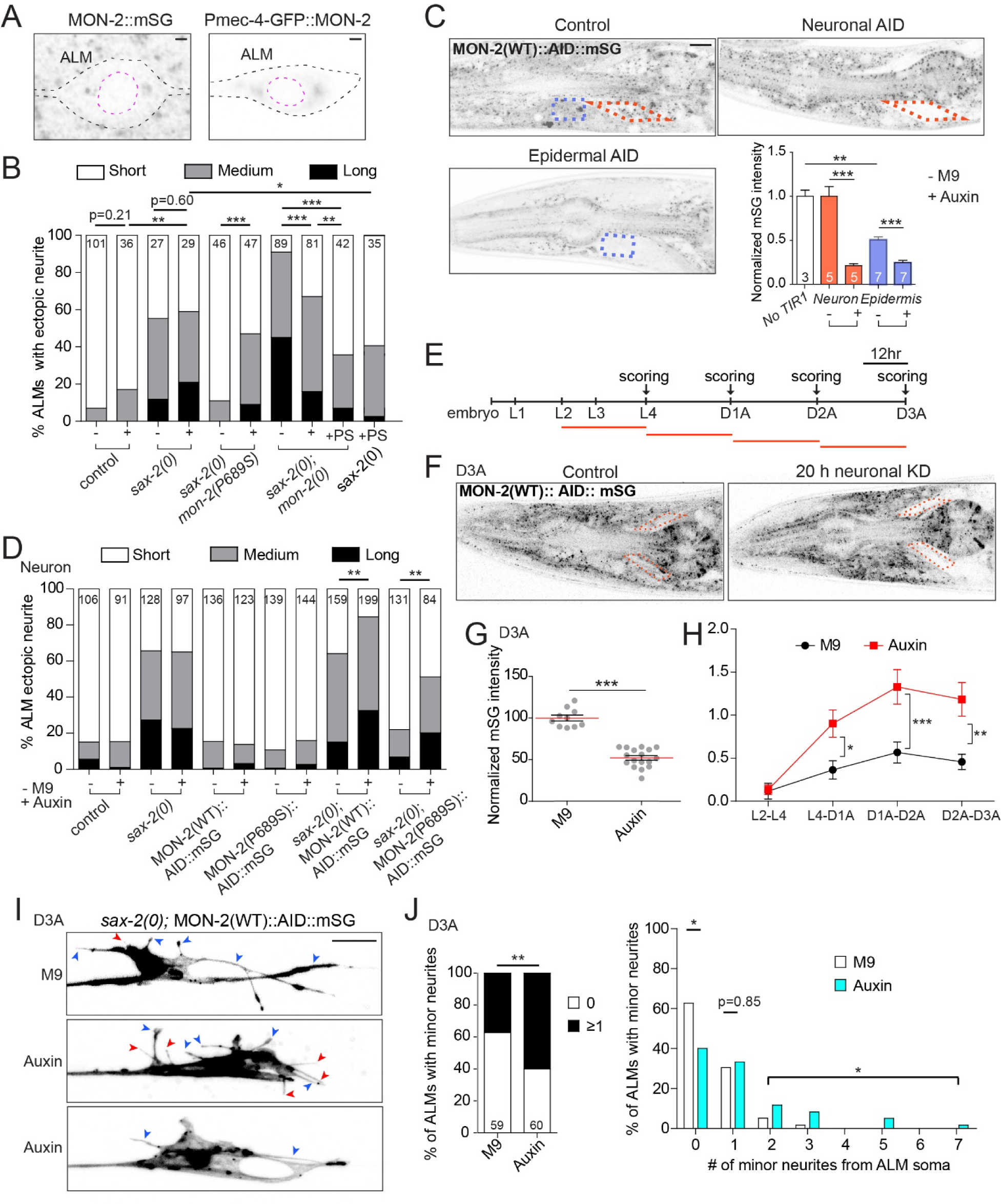
Mon-2 functions cell-autonomously in neurons to maintain neuronal morphology. (A) Expression of endogenous and transgenic MON-2. *Left*, MON-2::mStayGold (mSG) (*syb10084*) in ALM neuron and nearby epidermis. *Right*, expression of wild type MON-2 cDNA tagged with GFP at the N-terminus under the control of *mec-4* promoter (*juEx8545*). ALMs recognized with the co-injection marker P*mec-7*-RFP outlined with black dashed lines. The nuclei are outlined with red dashed lines. Scale = 1 µm. (B) Quantitation of ALMs with ectopic neurites. – and + signs represent samples without and with extrachromosomal arrays, respectively. Numbers inside bars represent the number of ALMs scored in each genotype. \*\**p*<0.01 and \*\*\**p*<0.001. Fisher’s exact test on the long-neurite fraction. (C) Images of head regions in 1-day old animals under untreated (M9 buffer) or chronic auxin treatment for tissue-specific depletion of MON-2::AID::mSG. The red and blue-dashed shapes indicate regions of interest (ROI) for quantitation of MON-2::AID::mSG in neurons and epidermis, respectively. AID stands for auxin-induced degradation. The graph shows quantitated MON-2::AID::mSG levels within ROIs. Numbers in bars indicate the number of animals subject to different conditions. T-test: \*\**p*<0.01 and \*\*\**p*<0.001. (D) Quantitation of ectopic neurites from mRFP-labelled ALM soma (*jsIs973*) in animals depleted of neuronal MON-2 under chronic auxin treatment. Numbers inside bars represent the number of ALMs scored in each genotype. Fisher’s exact test: \*\**p*<0.01 on the long-neurite fractions. (E) Timeline illustrates the developmental and adult stages with red lines indicating durations of 20 h auxin treatment. Black arrows indicate the point of time at which ALM morphology was scored. (F) Images of head regions from 3-day old adults under untreated and auxin (20 h) treatments. (G) Quantitation of MON-2::AID::mSG levels in neurons of 3-day old adults under untreated and acute auxin treatments. (H) Quantitation of minor ectopic neurites from ALM soma in animals under auxin treatment (20 h). T-test: \**p*<0.05, \*\**p*<0.01, and \*\*\**p*<0.001. (I) Images of ALM neurons in 3-day old adults after 20 h auxin treatment. Two images for auxin treatment represent two populations of ALMs with and without minor neurites. Blue and red arrowheads point to major and minor ectopic neurites, respectively. Scale = 10 µm. (J) Quantitation of ALMs with “0” or “≥1” minor neurites sprouting from the soma in 3-day old adults following 20 h auxin treatment from day 2 adult stage. *Left*, t-test: \*\**p*<0.01. *Right*, histogram binned by the number of minor neurites. Fisher’s exact test: \**p*<0.05. N=59-60.

To address whether MON-2 functions cell autonomously in neuronal morphology, we expressed wild-type *mon-2* cDNA tagged with GFP at the N-terminus specifically in TRNs. The resulting GFP::MON-2(+) fusion protein localized similarly to endogenous MON-2::mSG in ALM (Figure 2A). TRN-specific overexpression of GFP::MON-2(+) in wild-type did not alter ALM morphology (Figure 2B). TRN-specific expression of GFP::MON-2(+) in *sax-2(0) mon-2(0)* restored ALM morphology similar to *sax-2(0)* single mutant levels (Figure 2B), indicating that GFP::MON-2(+) retains function. Expression of GFP::MON-2(+) in *sax-2(0) mon-2(P689S)* TRNs abolished the ability of *mon-2(P689S)* to suppress ALM morphology defects of *sax-2(0)*. These data show that increased levels of wild-type MON-2 can compete with MON-2(*gf*) in neurons, confirming the semi-dominant nature of MON-2(P689S). Moreover, overexpression of GFP::MON-2(+) did not suppress the ectopic neurite outgrowth of *sax-2(0)* (Figure 2B), showing that increasing the expression level of wild type MON-2 is not sufficient to suppress *sax-2(0)* phenotypes. To determine whether MON-2 needs to act in neurons, we also expressed MON-2(+) in the epidermis. Epidermal-specific expression of MON-2(+) in *sax-2(0) mon-2(P689S)* did not significantly suppress TRN ectopic neurite outgrowth (Figure S2E). To further determine how *mon-2(gf)* changes MON-2 function, we performed similar transgenic studies with the P689S variant, denoted GFP::MON-2(PS). Overexpression of GFP::MON-2(PS) in *sax-2(0) mon-2(0)* TRNs significantly suppressed soma shape defects and ectopic neurite outgrowth (Figure 2B). Overexpression of GFP::MON-2(PS) in *sax-2(0)* TRNs also suppressed ALM defects compared to GFP::MON-2(+) in *sax-2(0)* (Figure 2B). These data indicate that MON-2 acts cell-autonomously to maintain neuronal morphology.

To better delineate spatiotemporal requirements for MON-2, we used auxin-inducible degron (AID)-mediated protein degradation (Zhang et al., 2015). We inserted AID sequence into *mon-2::*mSG KI (referred to as *mon-2*::AID::mSG) (Figure 1C), enabling depletion of endogenous MON-2 and quantitation of depletion levels based on mSG fluorescence intensity (Figure 2C). Tissue-specific depletion was achieved by expressing TIR1, which mediates ubiquitination of AID-tagged proteins, under the control of a pan-neuronal or epidermal promoter (Table S1) (Ashley et al., 2021). We first cultured MON-2::AID::mSG animals in the presence of auxin throughout development (see Methods). Under such treatment, we observed significantly decreased MON-2::AID::mSG expression in neurons and epidermis, based on fluorescence intensity in day 1 adults (Figure 2C). Epidermis-specific TIR1 expression decreased baseline levels of epidermal MON-2::AID::mSG fluorescence in the absence of auxin, likely reflecting leakiness of the P*col-10-*TIR1 driver (Pradhan et al., 2026). Upon auxin treatment, MON-2::AID::mSG expression was further depleted in the epidermis (Figure 2C). Pan-neuronal depletion of MON-2::AID::mSG had no effect in a wild type background and exacerbated *sax-2(0)* ectopic neurite defects (Figure 2D), consistent with our genetic analysis of *mon-2(0)*. Pan-neuronal depletion of MON-2(P689S)::AID::mSG in *sax-2(0)* abolished the suppression of neuronal morphology, quantitated by ectopic neurite outgrowth (Figure 2D). In contrast, epidermal depletion of WT and of *gf* mutant MON-2::AID::mSG in either control background or *sax-2(0)* did not affect ectopic neurite outgrowth (Figure S2E). These results further show that MON-2 functions cell-autonomously in neurons and that epidermal MON-2 does not affect TRN morphology.

To address when MON-2 function is important, we depleted neuronal MON-2::AID::mSG in *sax-2(0)* at different life stages (Figure 2E) (see Methods). We observed decreased MON-2::AID::mSG expression starting from 6 h auxin treatment; at least 20 h auxin treatment was needed to deplete ∼50% of the protein based on fluorescence intensity (Figure 2F, G). AID-mediated depletion of MON-2 during larval development (L2-L4) did not significantly affect ALM morphology visualized by RFP when scored in 1-day old adults (Figure 2H). When auxin was applied from L4 larval stage, by day 1 adults ALM exhibited more ectopic neurites than untreated controls (Figure 2H). Some neurites appeared thin and exhibited low mRFP intensity; hereafter, we refer to them as minor neurites. The minor neurites appeared transient, as some of them were no longer detected when the same animals were re-examined after 6-12 h later. We also performed auxin treatments on day 1 or day 2 adult *sax-2(0);* MON-2::AID::mSG and found that ALM neurons consistently exhibited more minor neurites than untreated controls (Figure 2H, I). In untreated day 3 adult *sax-2(0);* MON-2::AID::mSG animals, most ALMs either lacked minor neurites or had 1-3 minor neurites (∼40%) (Figure 2J). We treated animals for 20 h on day 2 and scored animals 24 h later and found the percentage of ALMs with minor neurites increased from 40 to 60%; some ALMs exhibited multiple minor neurites (Figure 2I, J). These results suggest MON-2 acts continuously in adult neurons to repress ectopic neurite outgrowth in the *sax-2(0)* background.

### MON-2 gain-of-function alterations reduce protein mobility and increase clustering

We next addressed whether gain of function mutation affects MON-2 localization by editing P689S in MON-2::mSG KI. The resulting MON-2(P689S)::mSG KI suppressed neuronal morphology defects of *sax-2(0)* (Figure S2A), confirming that the MON-2(P689S)::mSG KI retained function. In day 1 adults, MON-2(WT)::mSG formed discrete puncta in multiple tissues, whereas MON-2(P689S)::mSG formed larger clusters, particularly in epidermis (Figure 3A and Figure S3A, B). We observed similar larger fluorescent clusters with MON-2(G693R)::mSG KI (Figure S3A, B). We quantitated puncta size and found that MON-2(WT)::mSG epidermal puncta had an area of ∼0.17 ± 0.056 µm^2^ (Figure S3D). Defining clusters as regions of fluorescence signal greater than twice the average puncta area (i.e. > 0.35 µm^2^.) we found that MON-2(P689S)::mSG showed significantly increased clustering compared to MON-2(WT)::mSG (Figure S3C, D). We further assessed the dynamics of the MON-2(P689S)::mSG clusters in fluorescence recovery after photobleaching (FRAP) experiments and found that MON-2(P689)::mSG recovered at a 54% slower rate than MON-2(WT)::mSG (Figure 3A, B, C), indicating clustered P689S reduces the mobility of MON-2.

**Figure 3.**
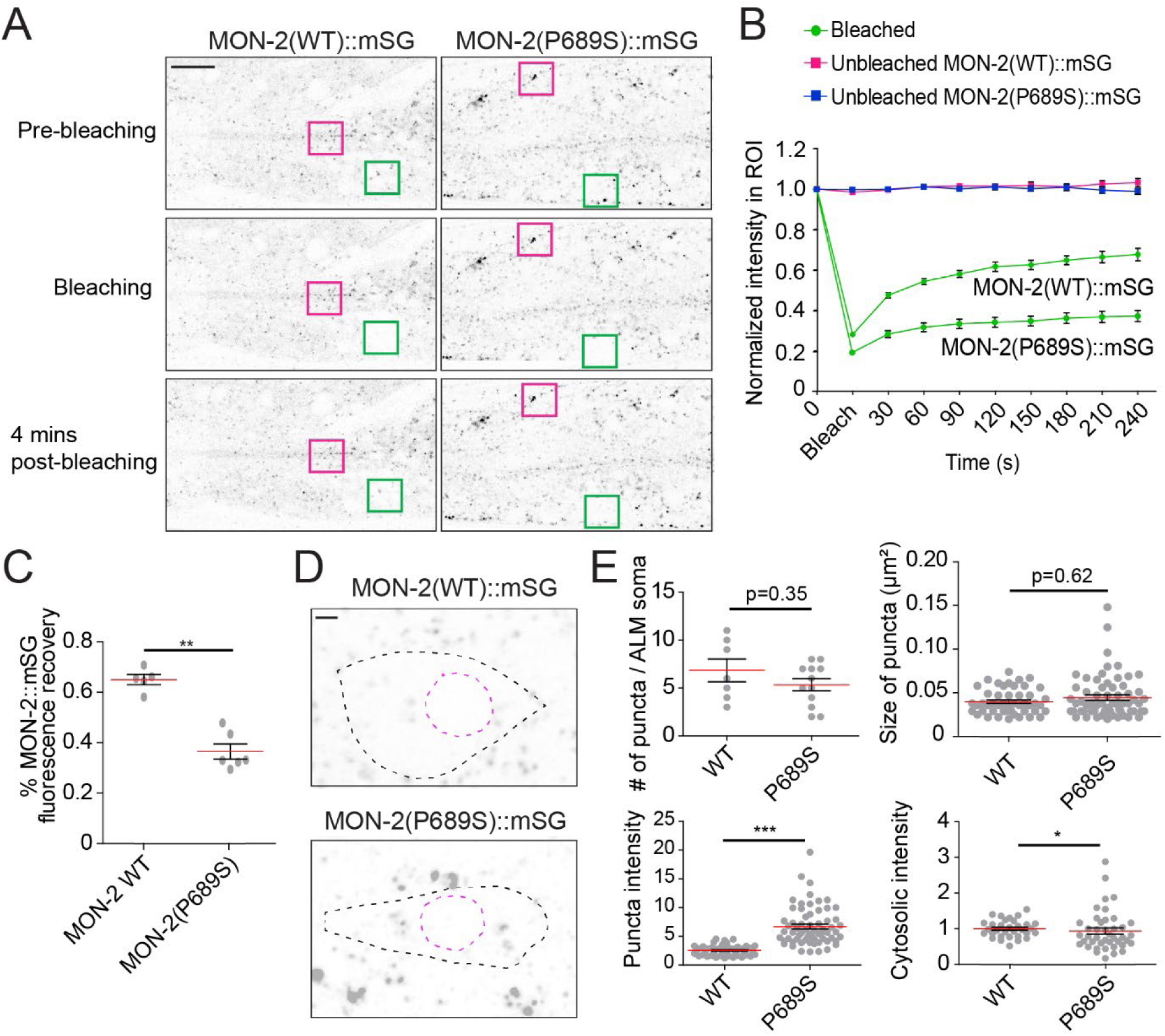
Dynamics of MON-2 in neurons. (A) Confocal images of head regions in L4 animals under fluorescence recovery after photobleaching (FRAP). Magenta and green boxes indicate unbleached and bleached region of interest (ROIs), respectively. (B) Changes in MON-2::mSG fluorescence intensity in ROIs over a 4-min period spanning pre- and post-FRAP. (C) Quantitation of fluorescence recovery measured at the 4-min post-FRAP time point. (D) Airyscan images (projections of 3-5 slices) displaying WT or gain-of-function mutant (P689S) of MON-2::mSG within ALMs recognized with the co-injection marker expressed under the control of a *mec-7* promoter (*jsIs973*) in 1-day old adults. ALM somas and nuclei are outlined with black and magenta dashed lines, respectively. Scale, 1 µm. (E) Quantitation of the number, size, and intensity of puncta and cytosolic MON-2::mSG in ALM soma of 1-day old adults. ROI is the entire ALM soma outlined in dotted lines as shown in (D). Red dotted lines outline the nucleus. N = 7-12 animals. \**p*<0.05 and \*\*\**p*<0.001. Mann-Whitney test.

The clustering of MON-2(P689S)::mSG began early in development. In 2-4 cell embryos, MON-2(WT)::mSG showed diffuse cytoplasmic and punctate localization, whereas visibly larger puncta of MON-2(P689S)::mSG were noticeable in 2-cell embryos and increased in number and size in 4-cell embryos (Figure S3E). Moreover, in 4-cell embryos, we detected clustered MON-2(P689S)::mSG along the plasma membrane with reduced cytoplasmic localization (Figure S3E). In larval animals, MON-2(P689S)::mSG exhibited clusters (Figure S3E), which increased in size during larval growth (Figure S3F).

To determine whether P689S affects MON-2 localization in neurons, we examined MON-2::mSG in the ALM soma. MON-2(P689S)::mSG puncta appeared markedly brighter in ALM than MON-2(WT)::mSG puncta (Figure 3D). The number and size of puncta in ALM were not significantly different between MON-2(P689S) and control (Figure 3E), but MON-2(P689S)::mSG puncta fluorescence intensity increased by threefold compared with MON-2(WT)::mSG (Figure 3E). Conversely, average cytoplasmic fluorescence intensity of MON-2(P689S)::mSG was decreased by ∼8% compared to that of MON-2(WT)::mSG (Figure 3E). Anti-FLAG tag western blots showed P689S did not significantly alter overall MON-2::mSG protein levels (Figure S3G). Together, these data demonstrate that MON-2(P689S) results in clustering of cytoplasmic MON-2 and reduced dynamics.

### MON-2 colocalizes with Golgi and select endosomes/lysosomes

We next addressed whether *mon-2(gf)* mutation affects localization of MON-2 to different organelles. GOLG-4 is the *C. elegans* ortholog of trans-Golgi resident GOLGA4 (Cao et al., 2024). In ALM soma, both WT and mutant forms of MON-2::mSG co-localized with mSc::GOLG-4 in large puncta adjacent to nuclei (Figure 4A, B). While MON-2(WT)::mSG and mSc::GOLG-4 puncta had intensity profiles with two distinct, well-separated peaks, MON-2(P689S)::mSG and mSc::GOLG-4 showed a single, seemingly merged peak in intensity (Figure 4C). In the epidermis surrounding ALM, some MON-2::mSG clusters co-localized with mSc::GOLG-4, but other puncta and clusters did not colocalize (Figure S4A, B). Furthermore, MON-2(P689S)::mSG increased the size of epidermal mSc::GOLG-4 clusters (Figure S4C), suggesting that *mon-2(gf)* may alter the Golgi.

**Figure 4.**
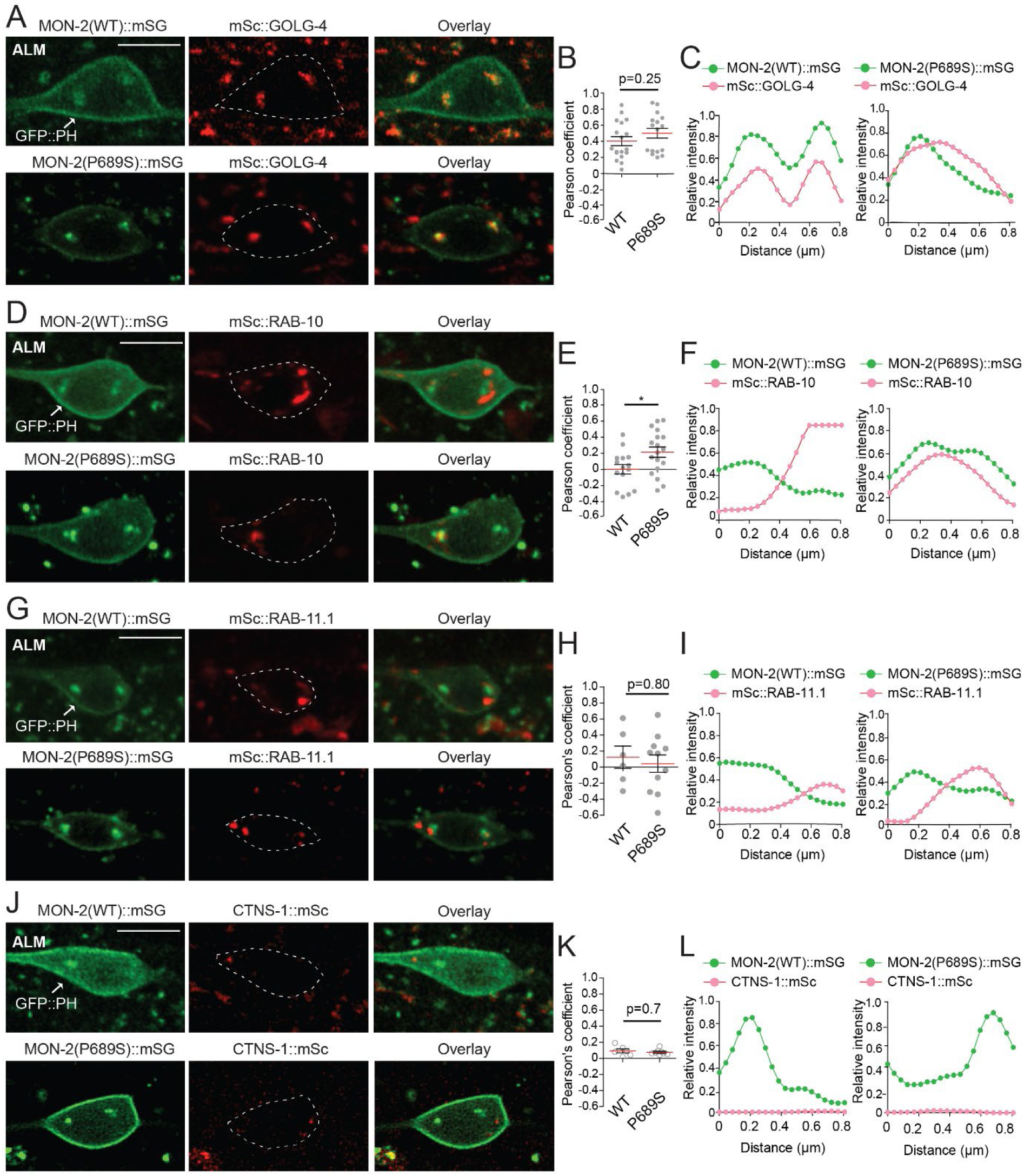
MON-2 localizes to Golgi and endosomal compartments. (A) Airyscan images (projection of >3-5 slices) of ALM labelled with the membrane marker (GFP-PH domain). White-dashed lines outline ALM soma. WT or mutant MON-2 tagged with mSG co-localized with endogenous mSc3::GOLG-4 in day 1 adults. Scale = 10 µm. (B) Quantitation of co-localization between MON-2::mSG and mSc::GOLG-4 in ALM soma, Pearson coefficient. Each data point indicates the degree of co-localization in each ALM. Mann-Whitney test. (C) Line scans of MON-2::mSG and mSc::GOLG-4 across regions concentrated with mSc::GOLG-4. (D) Airyscan images (projection of >3-5 slices) of ALM labelled with membrane marker (GFP-PH domain). White-dashed lines outline ALM soma. Mutant MON-2 tagged with mSG is co-localized with endogenous RAB-10, a recycling endosome marker, tagged with mScarlet3 (mSc) in L4 animals. Scale = 10µm. (E) Quantitation of co-localization between MON-2::mSG and mSc::RAB-10 in ALM soma. Pearson coefficient was calculated to determine co-localization within ROIs defined by areas concentrated with MON-2::mSG. Each data point indicates the degree of co-localization in each ALM. \**p*<0.05. Mann-Whitney test. (F) Line scans of MON-2::mSG and mSc::RAB-10 across regions concentrated with MON-2::mSG. (G) Airyscan images (projection of >3-5 slices) of ALM labelled with the membrane marker (GFP-PH domain). White-dashed lines outline ALM soma. RAB-11.1, a recycling endosome marker, is endogenously tagged with mScarlet3 (mSc). Scale = 10 µm. (H) Quantitation of co-localization between MON-2::mSG and mSc::RAB-11.1 in ALM soma. Pearson coefficient was calculated to determine co-localization within ROIs defined by areas concentrated with MON-2::mSG. Each data point indicates the degree of co-localization in each ALM. Mann-Whitney test. (I) Line scans of MON-2::mSG and mSc::RAB-11.1 across regions concentrated with MON-2::mSG. (J) Airyscan images (projection of >3-5 slices) of ALM labelled with the membrane marker (GFP-PH domain). White-dashed lines outline ALM soma. Endogenous CTNS-1, a lysosomal marker, is tagged with mScarlet3 (mSc). Scale = 10 µm. (K) Quantitation of co-localization between MON-2::mSG and CTNS-1::mSc in ALM soma. Pearson coefficient was calculated to determine co-localization within ROIs chosen based on MON-2::mSG signal. Each data point indicates the degree of co-localization in each ALM. Mann-Whitney test. (L) Line scans of MON-2::mSG and CTNS-1::mSc across regions concentrated with MON-2::mSG.

We next examined MON-2 localization to recycling endosomes using endogenously tagged RAB-10 (mSc::RAB-10 KI) and RAB-11 (mSc::RAB-11.1 KI). These two RAB GTPases localize to overlapping but distinct endosomal populations (Chen et al., 2006; Zou et al., 2015). In ALM soma, mSc::RAB-10 showed punctate expression in the central and peripheral areas (Figure 4D). MON-2(WT)::mSG was adjacent to some mSc::RAB-10 puncta but showed no co-localization (Figure 4D, E, F). In contrast, MON-2(P689S)::mSG exhibited partial co-localization with RAB-10 (Figure 4D, E, F). The endosomal marker RAB-11.1 displayed negligible co-localization with MON-2(WT)::mSG or MON-2(P689S)::mSG in ALM (Figure 4G, H, I). These observations suggest MON-2(P689S) may result in its redistribution to a subset of RAB-10-positive recycling endosomes in neurons.

We further asked whether MON-2(P689S) exhibits altered localization with respect to other organelles. Previous studies in embryonic cells have shown that *mon-2* may function in regulating LMP-1-positive endolysosomes (Beer et al., 2018). We therefore examined whether *mon-2(gf)* affected the lysosomal protein marker, CTNS-1/Cystinosin (Yu et al., 2008). In ALM and the surrounding epidermis, endogenous CTNS-1::mSc formed small puncta and displayed low co-localization with MON-2(WT)::mSG (Figure 4J, K, L and S4D, E). In ALM soma, the degree of colocalization of MON-2(P689S)::mSG with CTNS-1::mSc was similar to that of MON-2(WT)::mSG (Figure 4K). Interestingly, epidermal MON-2(P689S)::mSG showed significantly increased co-localization with CTNS-1::mSc (Figure S4D, E). Collectively, these results suggest that *mon-2(gf)* alters its association with different organelles in both neurons and epidermis.

We previously reported that the *C. elegans* P4B-ATPase TAT-5 exhibited punctate expression in two regions on opposite sides of the nucleus and the Dopey ortholog PAD-1 showed partial colocalization with endosomal RAB-5 and RAB-7 in neurons (Park et al., 2024). As MON2 proteins interact with P4B-ATPases and Dopey proteins in yeast and in non-neuronal mammalian cells (Barbosa et al., 2010; Mahajan et al., 2019; McGough et al., 2018), we further analyzed the spatial distribution of TAT-5 and PAD-1 relative to GOLG-4 in ALM using functional knock-in reporters. GFP::TAT-5B KI co-localized with mSc::GOLG-4 (Figure S4F, G), suggesting that the transmembrane protein TAT-5 primarily localizes to membranes of the trans-Golgi network in neurons. PAD-1::mNG displayed more broadly distributed puncta, and a subset of these puncta showed partial colocalization with mSc::GOLG-4 (Figure S4H, I). Based on partial colocalization of MON-2 with GOLG-4 (Figure 4A), we infer that in ALM soma TAT-5 and PAD-1 normally reside in Golgi and endosomal domains that overlap with MON-2.

### MON-2 regulates extracellular vesicle release from embryonic cells and neurons

Complete loss of *pad-1* or *tat-5* function results in embryonic lethality and adult sterility due to excessive EV release (Beer et al., 2018), whereas *mon-2* null mutants *(xh22* and *ju2279)* are largely viable. Previous studies using embryos and the plasma membrane marker PH_PLC1δ1_ had suggested that MON-2 has negligible effects on embryonic EV release from the plasma membrane (Beer et al., 2018). Here, we re-examined the role of MON-2 with more sensitive EV assays based on a degron-tagged version of the same plasma membrane marker (PH::CTPD) (Beer et al., 2019). RNAi-mediated knockdown of *mon-2* led to a two-fold increase in EV release (Figure 5A, B). N-terminal GFP tagging of endogenous PAD-1 (GFP::PAD-1 KI) causes a partial loss-of PAD-1 function (Fazeli et al., 2020), thereby elevating EV release 20-fold. *mon-2(RNAi)* in GFP::PAD-1 KI animals elevated EV release a further two-fold (Figure 5A, B). Conversely, the gain-of-function *mon-2(P689S)* mutation suppressed elevated EV release two-fold in GFP::PAD-1 KI embryos (Figure 5A, B). These results demonstrate that MON-2 activity can modulate EV release from embryos.

**Figure 5.**
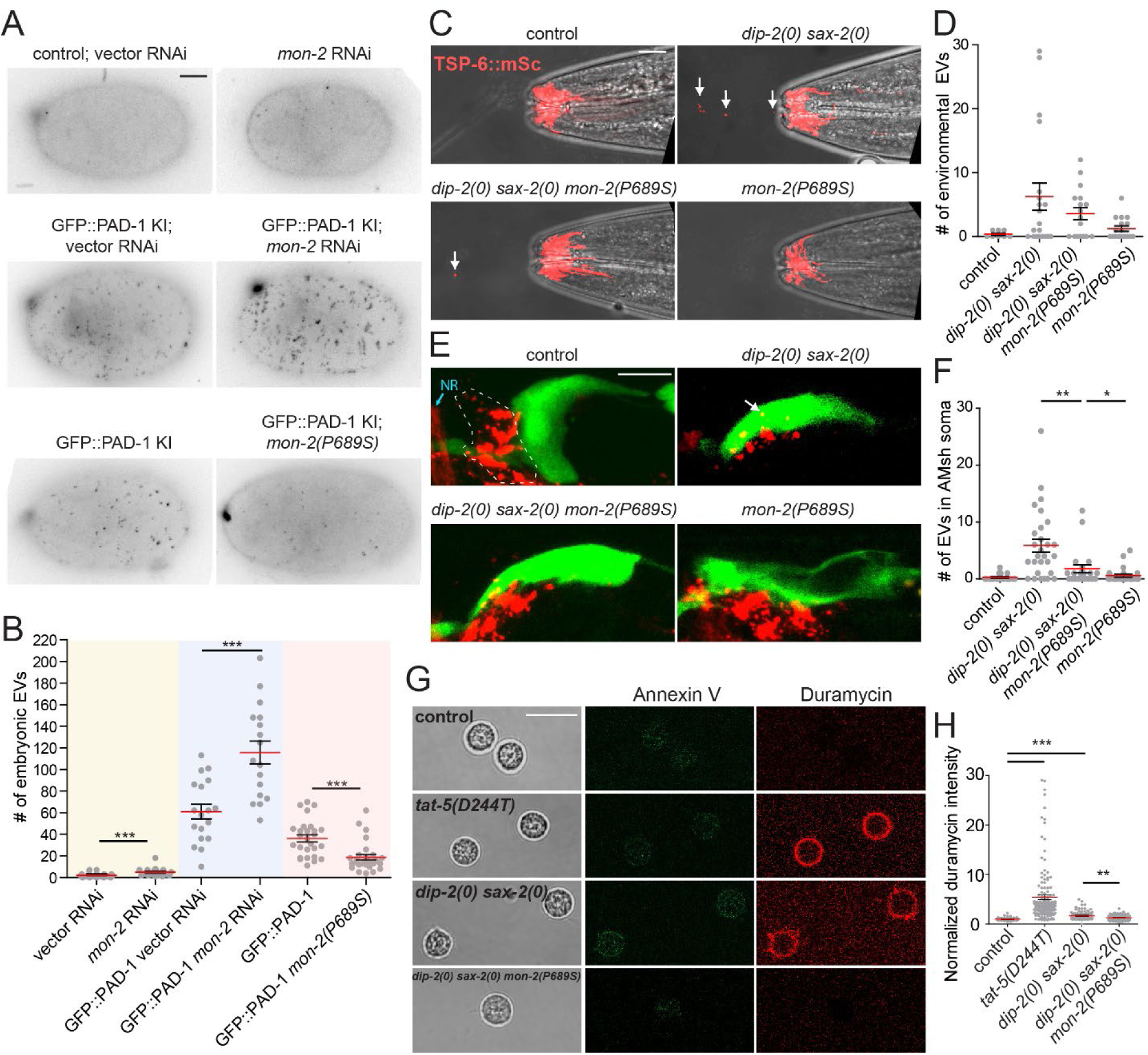
MON-2 regulates release of extracellular vesicles by neurons and embryonic cells. (A) Images of embryos with EVs (black punctate signals inside embryos) labelled by degron-tagged plasma membrane marker (PH::CTPD). Scale = 10 µm. (B) Quantitation of EVs in embryos harboring *mon-2* mutation or *mon-2(RNAi)* in WT or GFP::PAD-1 KI (*babIs1*) backgrounds. Each data point represents a single embryo. \*\*\**p*<0.001. Mann-Whitney test. (C) Confocal (LSM800) images of the nose tip region where EVs enriched with TSP-6::mSc were released into the environment. White arrows indicate environmental EVs. Scale = 10 µm. (D) Quantitation of environmental EVs released from day 1 adults. (E) Confocal (LSM800) images of the CFP-labelled amphid sheath (AMsh) soma near head neurons, which are enriched in TSP-6::mSc and outlined in white dashes. NR stands for nerve ring. (F) Quantitation of EVs accumulated in the AMsh soma of day 1 adults. Each data point represents the value measured in each animal. \**p*<0.05, \*\**p*<0.01. Kruskal-Wallis and Dunn’s post hoc test. (G) Images of sperm extracted from day 1 adult males. Surface Annexin V and duramycin staining indicates PS and PE exposure, respectively. Scale = 10 µm. (H) Quantitation of duramycin staining detected in the sperm membrane. \*\**p*<0.01, \*\*\**p*<0.001. Kruskal-Wallis and Dunn’s post hoc test.

MON-2::GFP accumulates in EVs trapped between embryonic cells after knockdown of the TAT-5 flippase (Beer et al., 2018). To assess whether *mon-2(gf)* affects EV release when *tat-5* is depleted, MON-2(WT)::mSG or MON-2(P689S)::mSG were treated with *tat-5* RNAi. Both MON-2(WT)::mSG and MON-2(P689S)::mSG accumulated between cells in embryos following *tat-5*(RNAi) (Figure S5A, B), indicating that decreasing *tat-5* levels elevated EV release even in the presence of *mon-2(gf).* Similarly, *mon-2(gf)* could not suppress the elevated EV release in *tat-5(D244T)* mutants due to a strong reduction in TAT-5 flippase activity (Figure S5C). These data suggest that TAT-5 acts downstream of MON-2.

*C. elegans* ciliated sensory neurons release ectosome type EVs containing TSP-6, the ortholog of the tetraspanin CD9 (Razzauti and Laurent, 2021). Such TSP-6::mSc-labelled EVs are released to the environment or taken up by adjacent glial cells (amphid sheath, AMsh). We previously reported that *dip-2(0) sax-2(0)* animals display elevated TSP-6+ EV release to the environment and uptake into glia (Figure 5C-F). While *mon-2(P689S)* single mutants did not exhibit altered EV release compared to control, *mon-2(P689S)* significantly suppressed glial uptake of EVs in the *dip-2(0) sax-2(0)* background (Figure 5E, F). *mon-2(P689S)* reduced the number of environmental EVs in *dip-2 sax-2,* though this was not statistically significant (Figure 5C, D), possibly reflecting high variability of EV production in *dip-2(0) sax-2(0)* animals. These findings suggest that MON-2(P689S) can inhibit neuronal EV release.

### MON-2 gain-of-function promotes PE asymmetry

The lipid phosphatidylethanolamine (PE) is normally concentrated in the inner leaflet of the plasma membrane. Maintaining phospholipid asymmetry in the membrane bilayer is important as PE exposure is accompanied by elevated EV release (Wehman et al., 2011). We previously reported that PE is exposed on the surface of *dip-2(0) sax-2(0)* cells (Park et al., 2024). To determine whether MON-2(P689S) restored PE asymmetry in *dip-2(0) sax-2(0)*, we deployed a phospholipid staining assay on cultured cells (Maniates et al., 2025). We used the PE-binding antibiotic peptide duramycin to label PE and the phosphatidylserine (PS)-binding protein Annexin V for PS exposed on the membrane surface of dying cells. As a positive control, we tested *tat-5(D244T)* ATPase-defective mutants, which displayed a ∼6-fold increase in duramycin staining on living cells (Figure 5G, H) (Maniates et al., 2025; Pitts et al., 2023). We confirmed that *dip-2(0) sax-2(0)* mutants exhibit a ∼2 fold increase in duramycin staining (Figure 5G, H). Gain of function in *mon-2* significantly suppressed duramycin binding to *dip-2(0) sax-2(0)* cells and did not affect Annexin V binding (Figure 5G, H). These results indicate that *mon-2*(*gf*) can restore PE plasma membrane asymmetry.

PE flipping can be regulated by changing TAT-5 localization from the plasma membrane to endolysosomes (Beer et al., 2018). We next examined whether MON-2(P689) might alter TAT-5 localization. As previously reported (Park et al., 2024), GFP::TAT-5B localizes to the plasma membrane and large granules in oocytes (Figure S5D). We found that neither gain nor loss of function in *mon-2* altered TAT-5 localization to the plasma membrane or granules in oocytes (Figure S5D). This result suggests that MON-2 is likely to regulate the flippase activity of TAT-5 rather than its localization.

### MON-2(P689S) redistributes to the plasma membrane and regulates PAD-1

We previously found that the gain-of-function mutant form of PAD-1 displays re-localization to the plasma membrane in oocytes (Park et al., 2024). We therefore asked whether *mon-2(gf)* affects its localization in oocytes. MON-2(WT)::mSG were observed mostly in cytoplasm as small puncta and enriched on large vesicles with a visible lumen (‘granules’) (Figure 6A). Both MON-2(P689S)::mSG and MON-2(G693R)::mSG showed increased fluorescence intensity at the oocyte plasma membrane compared to control, along with decreased diffuse cytoplasmic signals (Figure 6A, B). The intensity of MON-2(P689S)::mSG and MON-2(G693R)::mSG at granules was similar to that of MON-2(WT)::mSG (Figure 6A, B). These results imply that EV-suppressing MON-2(*gf*) becomes enriched at the plasma membrane.

**Figure 6.**
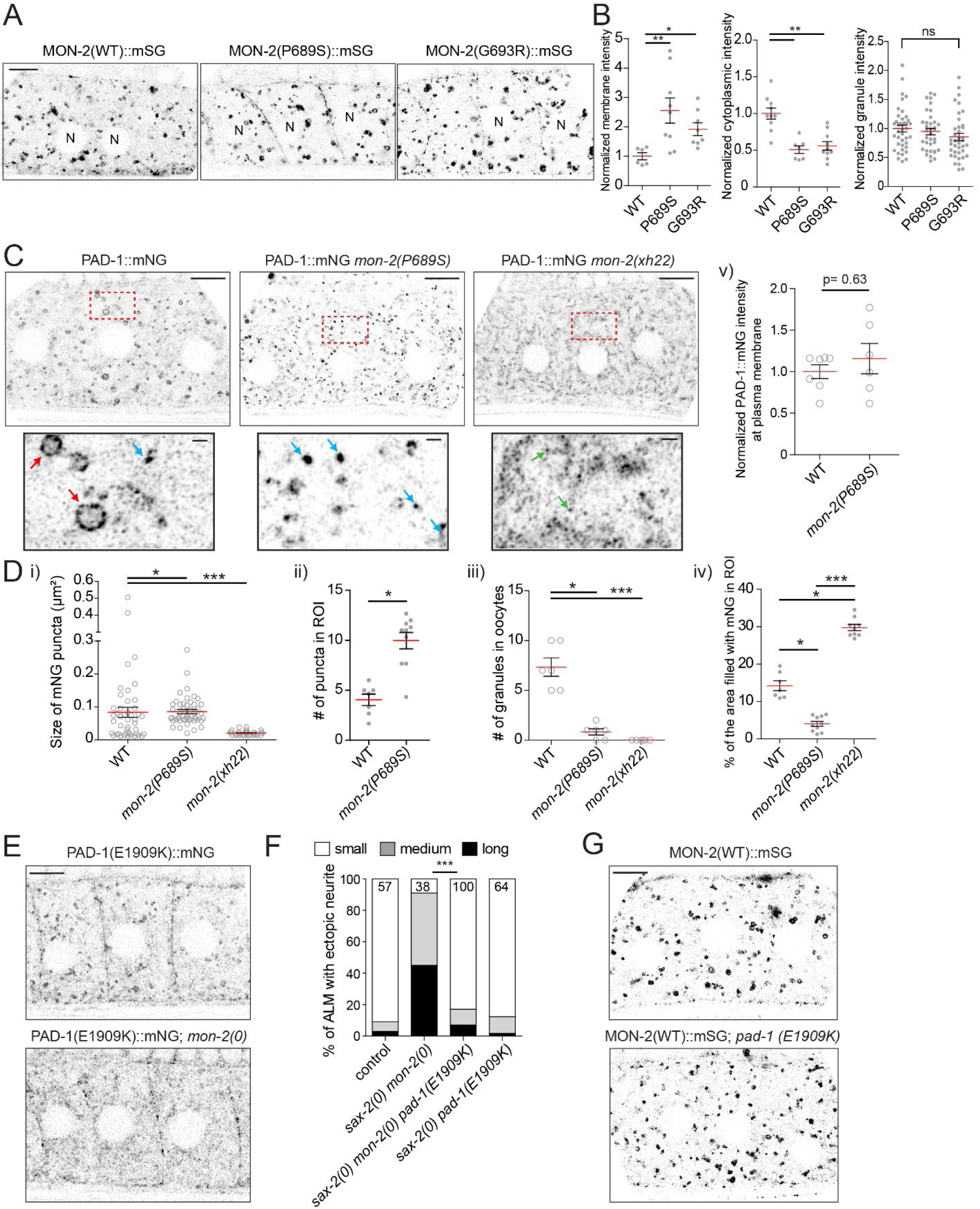
*mon-2(gf)* alters PAD-1::mNG localization. (A) Airyscan images of oocytes in 1-day old adults expressing variants of MON-2::mSG. Gain-of-function mutants exhibit partial membrane association. N indicates nucleus. Scale = 10 µm. (B) Quantitation of MON-2 localization in oocytes. *Left,* normalized MON-2 expression in the plasma membrane. *Middle,* normalized cytosolic MON-2 expression. *Right,* normalized MON-2 expression on granules. \**p*<0.05, \*\**p*<0.01, and \*\*\**p*<0.001. Kruskal-Wallis and Dunn’s post hoc test. (C) *Top*, PAD-1::mNG localization in oocytes with *mon-2* mutant backgrounds. Gain-of-function and loss of function mutations in *mon-2* differently affect the localization of PAD-1. Red dashed boxes indicate regions magnified in the images below; red arrows point to vesicular structures called granules, blue arrows point to examples of typical puncta, and green arrows point to tiny punctate signals abundant in *mon-2(0)*. Scales = 10 µm and 1 µm (in magnified images). (D) Quantitation of PAD-1::mNG in 1-day old control and *mon-2* mutants. Red dashed boxes in (C) are ROIs (12.8 x 7.7 µm) for i, ii, and iv. i) the area of PAD-1 mNG puncta; ii) the number of puncta (≥0.1 µm^2^) was counted in ROI. Each data point represents the value measured in each oocyte; iii) the number of granules in each oocyte. Each data point represents the value measured in each oocyte; iv) the area occupied by PAD-1 mNG was measured in ROI to show the distribution of PAD-1::mNG; and v) normalized intensity of PAD-1::mNG at the plasma membrane. ROI is the interface between adjacent oocytes. Each data point represents the value measured in each oocyte. \**p*<0.05, \*\*\**p*<0.001. Mann-Whitney test and Kruskal-Wallis followed by Dunn’s post hoc test. (E) Images of oocytes at single focal plane expressing gain-of-function mutant form of PAD-1::mNG in *mon-2(xh22)* loss-of-function mutant background. Scale = 10 µm (F) Quantitation of ALMs with various lengths of ectopic neurites. N = 54-100. \*\*\**p*<0.001. t-test and Kruskal-Wallis followed by Dunn’s post hoc test. (G) Airyscan images of oocytes at single focal plane expressing WT MON-2::mSG in WT and *pad-1(gf)* backgrounds. Scale = 10 µm. All the above images were acquired from 1-day old adults.

**Figure 7.**
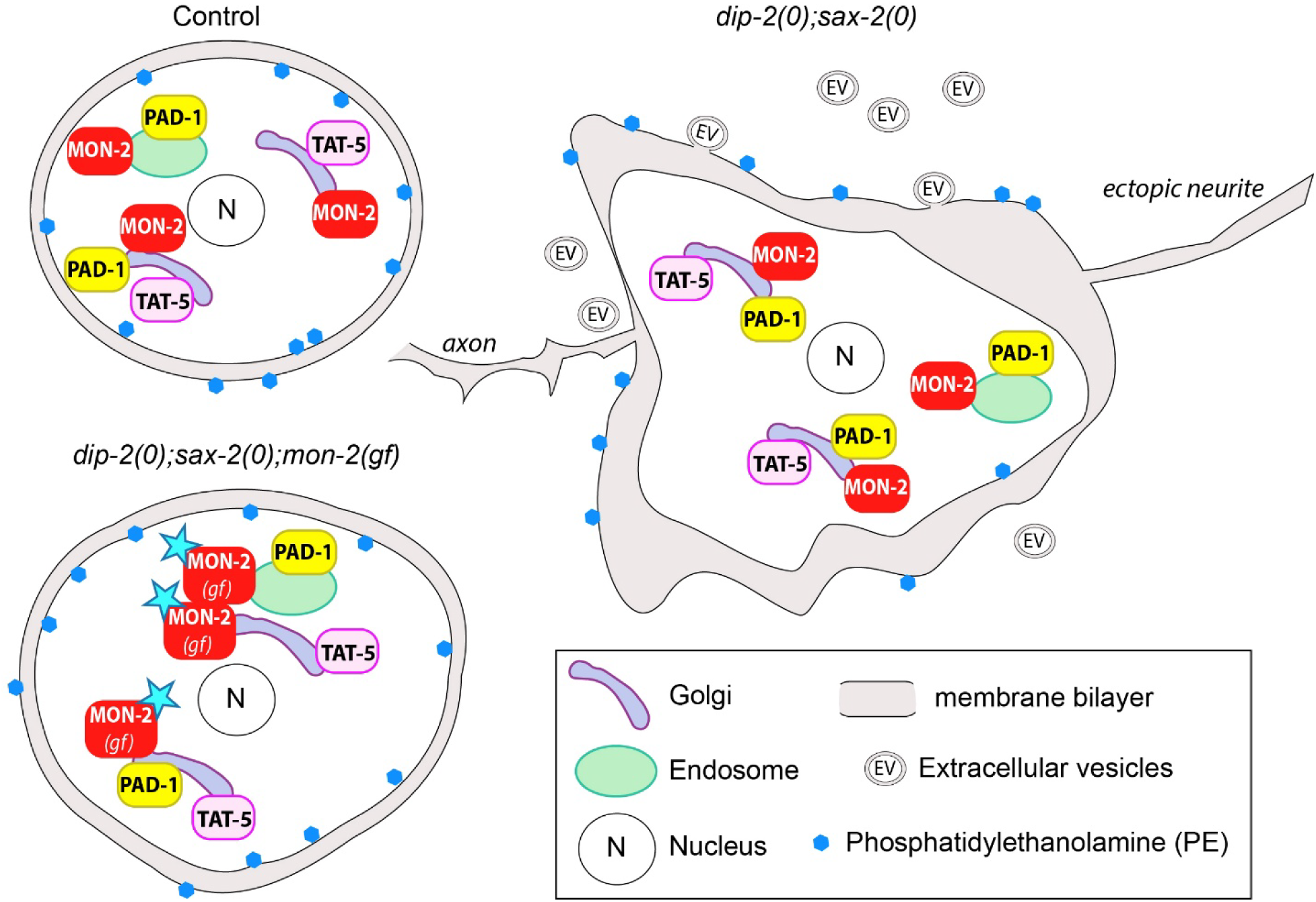
Model of MON-2 function in neuronal morphology maintenance. In normal adult neurons, MON-2 and TAT-5 are primarily localized to the Golgi while PAD-1 is localized to multiple organelles including the Golgi and endosomes. In the absence of DIP-2 and SAX-2, neuronal morphology is altered, as evidenced by the misshapen soma, ectopic neurite outgrowth, and defective axons. These morphological defects are correlated with disrupted PE asymmetry in the plasma membrane bilayer and elevated EV release. Introduction of gain-of-function mutation in *mon-2* gene causes clustering of MON-2 protein and increased association of the protein with the recycling endosome. Consequently, enhancing the activity of MON-1 leads to restoring neuronal morphology.

Previous studies have shown that yeast and mammalian MON2 proteins can recruit Dop1/Dopey to Golgi and to early and recycling endosomes (McGough et al., 2018; Zhao et al., 2020). We next investigated how MON-2 affects PAD-1 localization. Similar to MON-2 localization in oocytes, functional PAD-1::mNG KI localizes to small puncta (0.076 ± 0.018 µm^2^) and granules, as well as to a cytoplasmic pool (Figure 6C, Di). In *mon-2(xh22)* null mutant oocytes, PAD-1::mNG cytoplasmic puncta and granules were reduced in size and intensity, resulting in increased cytoplasmic signal (Figure 6C, Di, Diii, Div). In contrast, PAD-1::mNG cytoplasmic puncta were increased in *mon-2(gf)* mutant oocytes and fewer granules were formed (Figure 6C, Di, Dii, Diii). However, *mon-2(gf)* did not detectably increase PAD-1::mNG association with the plasma membrane (Figure 6C, Dv). These results show that MON-2 regulates PAD-1 localization to intracellular organelles rather than the plasma membrane.

Finally, we asked how a gain-of-function mutant of PAD-1 interacts with MON-2. PAD-1(*gf*)::mNG displays enhanced plasma membrane localization, and this was also seen in *mon-2(0)* mutants (Figure 6E), suggesting PAD-1(*gf*) does not require MON-2 to localize to the plasma membrane. Conversely, *pad-1(gf)* did not alter MON-2::mSG subcellular localization to granules, puncta, or cytosol or cause MON-2::mSG to localize to the plasma membrane (Figure 6G). These results suggest that the plasma membrane localization of PAD-1(*gf*) or MON-2(*gf*) are independent of each other. Finally, we found that *pad-1(gf)* could still suppress ALM morphology defects in a *sax-2(0)* background lacking MON-2 (Figure 6F), suggesting that PAD-1(*gf*) does not require MON-2 to regulate neuron morphology.

## Discussion

### MON-2 maintains the morphology of mature neurons

Using unbiased screens in a sensitized background, we identify a key role for MON-2 in maintaining neuronal morphology in adult *C. elegans*. Prior studies have shown that the MON2 family is involved in retrograde and bidirectional intracellular trafficking in yeast and in non-neuronal mammalian cells, as well as EV release from *C. elegans* embryos. We find that MON-2 functions cell autonomously in adult neurons to control EV release and morphology. Further, we show MON-2 to be continuously required in mature neurons to maintain their morphology. MON-2 affects PE asymmetry in the plasma membrane, most likely via the major PE flippase, TAT-5. Our work reinforces the importance of phospholipid asymmetry in maintaining adult neuron morphology.

### MON-2 function is modulated by the loop between HDS1 and HDS2

Our unbiased screening identified two gain-of-function mutations in MON-2’s Homology Downstream of Sec7 (HDS) domain, implicating this region in control of MON2 function. Several studies have implicated the HDS domains in specificity of membrane targeting of Sec7 and related ArfGEFs. The HDS1 of yeast SEC7 is necessary for liposome membrane binding and important for localization to TGN (Richardson et al., 2012). The HDS1 and HDS2 of GBF1 are important for Golgi membrane localization and HDS1 binds specific phosphoinositides (Meissner et al., 2018; Pocognoni et al., 2018). The AlphaFold-prediction of MON-2 structure reveals that the two mutated residues reside in a loop between alpha-helical HDS1 and HDS2 subdomains (Figure 1D). Similarly, the CryoEM structure of Sec7 contains a disordered region (H-loop) between HDS1 and HDS2 (Brownfield et al., 2024). Liposome flotation experiments indicate the H-loop is critical for lipid-membrane binding of Sec7 (Brownfield et al., 2024). Like Sec7, Mon2 specifically localizes to Golgi and endosomes; mammalian MON2 specifically binds liposome membranes reconstituted with phosphatidic acid PA (Mahajan et al., 2019). Although specific lipid binding sites within MON2 have yet to be characterized, our isolation of *gf* mutations in *mon-2* points to the HDS1-HDS2 loop as potentially being a critical region for membrane binding, analogous to other ArfGEFs. An important question for future work is whether the *mon-2(gf)* mutations affect lipid binding strength or specificity.

### *mon-2(gf)* mutations affect localization and mobility

Whereas in yeast cells MON2 proteins are primarily Golgi localized (Gillingham et al., 2006), in animal cells they also localize variably to endosomal compartments (Zhao et al., 2020). Our analysis of MON-2 localization based on functional endogenously tagged proteins is broadly consistent with MON-2 localizing both to Golgi and endosomal compartments with the precise distribution dependent on the cell type. In multiple cell types we find *gf* mutations cause subcellular clustering. We interpret this as in part due to a more stable interaction with GOLG-4-positive Golgi compartments but also due to increased localization to more punctate GOLG-4-negative compartments. Mammalian Dopey1-MON2 complex has been shown to mediate peripheral positioning of the recycling and late endosomes, lysosomes, and ERES, as well as the expansion of the Golgi in non-neuronal cells (Mahajan et al., 2019). MON-2(*gf*) may affect both Golgi expansion and the peripheral positioning of endosomes. Notably, mammalian MON2 primarily localizes to RAB-4+ recycling endosomes (Zhao et al., 2020). As *C. elegans* does not have a direct ortholog of RAB-4, RAB-10 might label an equivalent recycling endosome (RE) subpopulation, suggesting MON-2(*gf*), which partially co-localizes with RAB-10 in neurons, may interact with this RE subpopulation. As mammalian MON2 has been reported to drive separation of recycling endosomes from early endosomes (Zhao et al., 2020), speculatively MON-2(*gf*) may enhance segregation of endosomal compartments near the plasma membrane and facilitate recycling of endocytosed proteins back to the plasma membrane. Our current endogenously tagged MON-2 knock-ins were not bright enough for close examination of cortical MON-2 dynamics *in vivo*, however this remains an important avenue for future studies.

### The relationship of MON-2, PAD-1, and TAT-5 in EV release

Mammalian MON2 can form a complex with Dopey and ATP9A (McGough et al., 2018), the counterparts of *C. elegans* PAD-1 and TAT-5, suggesting these proteins function in a common pathway. However, the structure or stoichiometry of these complexes is unknown, and there is evidence for MON2 functioning independently of this complex (McGough et al., 2018). Our data are consistent with MON-2 affecting TAT-5 flippase activity similar to PAD-1, based on their shared ability to regulate PE exposure on the surface of cells (Beer et al., 2018). Both MON-2(*gf*) and PAD-1(*gf*) become enriched close to TAT-5 in the plasma membrane of oocytes and suppress EV budding from the plasma membrane of neurons and embryos (Park et al., 2024). We found that *mon-2(gf)* mutations did not affect PAD-1 localization to the plasma membrane in oocytes, raising the possibility that MON-2 can activate TAT-5 independent of PAD-1. *mon-2(gf)* partially suppressed the effects of *pad-1* partial loss-of-function, suggesting that the gain of MON-2 function may not fully bypass PAD-1 function in TAT-5 regulation. Conversely, we found that PAD-1(*gf*) suppressor activity did not require MON-2. As MON-2 and PAD-1 are both predicted to be large alpha-solenoid proteins, it will be important to determine if MON-2 and PAD-1 can bind and activate TAT-5 independently or whether the three proteins need to act together to form a functional TAT-5-PAD-1-MON-2 complex.

Overall, our data suggest that MON-2 affects PAD-1 localization in a manner distinct from previously characterized PAD-1(*gf*) variants, yet both MON-2(*gf*) and PAD-1(*gf*) appear to act via TAT-5. In neurons, TAT-5 is primarily associated with the Golgi. As Neo1p, the yeast ortholog of TAT-5, maintains plasma membrane lipid asymmetry via endosomal lipid asymmetry (Takar et al., 2016), TAT-5 may maintain plasma membrane lipid asymmetry by regulating lipid asymmetry at the Golgi or through trafficking among the Golgi, endosomes, and the plasma membrane,

Previous studies showed that loss of *mon-2* alone did not cause order-of-magnitude changes in EV release (Beer et al., 2018). Using quantitative EV assays, we show that MON-2 activity can fine-tune EV release in WT and sensitized backgrounds. Our current and previous data demonstrate that two-fold changes in EV quantity are functionally relevant to maintaining neuronal morphology (Park et al., 2024). As EV overproduction can also be lethal (Wehman et al., 2011), precise tuning of EV production via regulators such as MON-2 may be critical in normal physiology and resilience. Collectively, our study demonstrates that MON-2 plays a role in regulating PE asymmetry to control EV release for cellular morphology maintenance.

### MON-2 and maintenance of adult neuron morphology

The role of the MON2/Dopey/ATP9A pathway in neural health and disease remains to be fully investigated. MON-2, like Dopey and ATP9A, is enriched in human brain tissue (Zhang et al., 2024). Mutations in Dopey genes have been linked to several neurological diseases (reviewed in (Moliere et al., 2022)). Loss of ATP9A in humans has been linked to neurodevelopmental disorders including intellectual disability and ADHD (Mattioli et al., 2021; Meng et al., 2023; Vogt et al., 2022). ATP9A null mice exhibit abnormal neurite morphology and synaptic transmission in the primary motor cortex and hippocampus (Meng et al., 2023). As MON2 functions closely with Dopey and P4B-ATPases, further analysis of MON2 in human neurons could shed light on how this pathway contributes to neuronal health. Notably, loss of function in *mon-2* alone has minimal effects on neuronal or organismal morphology; analysis of sensitized backgrounds was necessary to reveal MON-2’s functions. MON-2’s role in aging was also detected in sensitized conditions in non-neuronal cells (Jung et al., 2021). Our work suggests that the MON-2 pathway may play protective roles during aging of multiple cell types.

## Methods

### C. elegans genetics

The wild-type *C. elegans* strain used is N2 Bristol (Brenner, 1974). Unless otherwise stated, strains were maintained at 20°C on Nematode Growth Media (NGM) plates seeded with *E. coli* OP50. Strains were constructed using standard procedures which include crossing using males, visually detecting behavioral and/or morphological phenotypes, and genotyping for mutant alleles. Newly generated alleles/transgenes, strains, primers, and plasmids are listed in Supplementary Tables 1-4 (Table S1-4).

### Forward genetic screen

We mutagenized L4 animals of strain CZ27791 [*dip-2(gk913988) zdIs5; sax-2(ky216)*] as previously described (Park et al., 2024) except that EMS concentration was reduced to 25 mM. Briefly, we screened F_2_ progeny for normal body morphology (‘non-Dpy’) as well as improved growth and reproduction. We then further screened candidate suppressors based on TRN soma and axon morphology. These suppressors were outcrossed to CZ27306 [*zdIs5*; *sax-2(ky216)*]. Whole genome sequencing (BGI Americas) was obtained for outcrossed and non-outcrossed suppressors. The Galaxy platform was used to analyze raw sequence files with a custom workflow; homozygous and heterozygous variants were determined by comparison to WormBase reference N2 sequence (ce11) and to a reference lab copy of N2 (CZ21293); variants present in CZ21293 were not considered further. We focused on variants present in the suppressor strains but not in CZ27791 with quality scores >100 and coverage >20.

### CRISPR gene editing

The MON-2::mSG KI (*syb10084*) was generated by SunyBiotech. To generate mutations of interest, we employed CRISPR gene editing using a modified *dpy-10* co-CRISPR strategy (Arribere et al., 2014). The following reagent concentrations and volumes were used for all CRISPR-mediated modifications: 0.5 μl of 200 µM crRNA of interest, 0.5 μl of 100 µM of *dpy-10* crRNA, 1.5 μl of 100 µM of tracrRNA, and 3.5 μl of 40 µM of Cas9 protein (QB3 MacroLab, UC Berkeley). To introduce missense and deletion mutations into *mon-2*, 0.5 μl of 200 µM of *mon-2* crRNA (SD21763) and 0.5 μl of 10 µM of each repair template (ultramer from IDT) containing different mutations were injected into CZ10175 and PHX10084. To insert auxin-induced degradation (AID) sequence encoding 48 amino acids composed of AID* and the 4 additional amino acids (GAGA) between the linker and mSG at the C-terminal end of *mon-2* gene in PHX10084, animals were injected with a crRNA (SD22223) targeting the linker and a purified PCR product containing AID sequence (52ng/ul) amplified using SD22221 and SD22222 oligos. To insert 3X FLAG tag following mSG in PHX10084, animals were injected with a crRNA (SD22311) targeting the 3’ UTR of *mon-2* gene and a purified PCR product containing 3X FLAG sequence amplified using SD22315 and SD22316 oligos. All injected animals were grown at 25°C, and F_1_ Dpy and Rol animals picked 3-4 days later. After obtaining desired edits, animals were outcrossed to remove *dpy*-*10* mutation. Detailed information on crRNA and related reagents is provided in Table S2 and S3.

### Transgene construction and germline transformation

We generated a ∼4.9 kb *mon-2* cDNA by PCR with SD21889 and SD21890 from N2 cDNA library. The full-length cDNA mostly matched the longer isoform b annotated in WormBase except for an additional 12 nucleotides from the intron at the exon 11 / intron junction. This cDNA was inserted into pCR8, and the resulting plasmid (pCZGY3688) was then used for LR reaction with pCZGY603 for TRN expression and pCZGY3639 for epidermal expression to generate clones pCZ3689 and pCZ3690, respectively. Plasmids were injected at 5 ng/µl with 30 ng/µl of P*ttx-3*-mScarlet-I or P*gcy-8-*RFP and 70 ng/µl of pBluescript as filler DNA. Multiple transmitting extrachromosomal arrays were kept for quantitative analysis. Detailed information on oligos and transgenes is provided in Table S2 and S4.

### Quantitation of brood size

One L4 animal was placed in a plate, allowed to lay eggs for a day, and transferred to a new plate every day for four consecutive days, and the number of eggs laid in each of five plates was counted and combined to obtain the total number of eggs laid by the animal. To quantify the percentage of viable eggs, an L4 animal was single-housed, allowed to lay eggs for 2 days and then transferred to new plates 2 days in a row. The number of eggs laid on the first plate was counted and two days later the number of hatched animals were counted to calculate the percentage of viable eggs. The same procedure was done with the second and third plates where the animal laid eggs.

### Characterization of neuronal morphology

TRNs were labeled with Pmec-4-GFP(*zdIs5*). A Zeiss Axio Imager M2 compound microscope was used to score neuronal morphology in animals anesthetized using 2 mM levamisole in M9 buffer. In scoring ALM ectopic neurites, any projections from the ALM soma other than the anterior axon were measured and scored as “ectopic posterior neurite” if longer than 10 µm. PLM overshooting is defined as PLM axon growing past the posterior end of ALM soma.

### AID-mediated MON-2 depletion

Auxin (indole-3-acetic acid; IAA; Sigma) containing plates were prepared by pouring 5 mM IAA solution diluted with M9 buffer from a 400 mM IAA stock solution in ethanol. Control plates were prepared in parallel by pouring a mixture of M9 buffer and ethanol. Both control and auxin plates were air-dried overnight at room temperature without light exposure. For chronic depletion experiments, L4 animals were placed onto auxin-containing plates. After 3 days, their L4 progeny were transferred to new auxin-containing plates and scored the next day. For acute depletion experiments, animals were divided into three treatment groups: (i) 12-14 h treatment from L2 to L4, (ii) 24 h treatment from L4 to day 1 adulthood, and (iii) 24 h treatment from day 1 to day 2 adulthood. Untreated control groups were prepared in parallel. At the end of each treatment, neuronal morphology was scored as described above.

### Microscopy, confocal, and Airyscan microscopy

Most confocal fluorescence images were acquired with Zeiss LSM900 (Axio Observer.Z1/7) confocal microscope using a PlanApochromat 63x/NA1.4 oil immersion objective lens. Imaging of TSP-6::mSc EVs used a Zeiss LSM800 confocal (see below). Bright field images of gross morphology of animals with any genotype were taken either on a Zeiss Axio Imager M2 compound scope or Zeiss LSM900 confocal microscope at 10x magnification under identical settings. For Zeiss Airyscan imaging, animals were immobilized with 10 mM levamisole and mounted on a 4% agar or 10% agarose pad. Images were acquired using a Plan-Apochromat 63x/NA 1.40 oil immersion objective using Zeiss LSM900 microscope (Axio Observer.Z1/7) equipped with Airyscan 2. In Zen 3.4(Blue) software, SuperResolution mode with ‘Best Signal’ detection setup was selected. The laser for green fluorescence was set at 488 nm (470-525), 1.5-5% laser power and 800 V detector gain. The laser for red fluorescence was set at 561 nm (550-617), 12-15% power, and 800 V detector gain. Scans were in frame mode with unidirectional scan direction and scan speed of 7. For Airyscan SR imaging we used autofilter with Super Resolution values from 7.5-8.4. For maximum intensity projections of z-stack images we used Fiji ImageJ.

### Quantitation of clustering and membrane association of MON-2

To quantitate MON-2::mSG clustering in the head region, threshold was adjusted in images of interest so that fluorescent puncta were selected while diffuse/background fluorescence was excluded. Subsequently, any puncta with area of >1 µm^2^ was defined as a cluster within the ROI (a box drawn to include the head from the nose tip to the anterior end of posterior pharyngeal bulb) in a stack of three consecutive slices. The number and area of clusters were counted and measured in ROI using the particle analysis function in Fiji ImageJ. For the epidermal and neuronal cluster quantitation, threshold was set in images and then ROI (25.5 x 15.3 µm) was drawn right below the soma of ALM followed by measuring the size of clustering using the particle analysis function.

To quantitate association of MON-2::mSG with the plasma membrane in oocytes, the central focal plane from a stack of images was chosen where the nucleus of an oocyte was most clearly recognized. The intensity of signal was then increased to the maximum to recognize the boundary (plasma membrane) between oocytes. Subsequently, a segmented line was drawn along the boundary from the dorsal top edge to the ventral bottom edge of the oocyte, followed by measuring the mean intensity within the line. This measuring was repeated in the slice one above and below the central focal plane; the intensity of MON-2::mSG in the plasma membrane was averaged from 3 consecutive slices. In a similar manner, cytoplasmic and granular MON-2 signals were analyzed by measuring the mean intensity of line segments randomly drawn in the cytoplasm and of outlines drawn around MON-2-positive granules.

### Quantitation of PAD-1::mNG in oocytes

From a stack of images, the central focal plane was chosen where the nucleus of an oocyte was most clearly recognized, and an ROI (12.8 x 7.7 µm) was drawn slightly above the nucleus in Fiji ImageJ. The threshold was set and subsequently area occupied by PAD-1::mNG was measured in the ROI at the central plane, the one above, and the one below, and was averaged for each oocyte. Similarly, the number of puncta with area ≥ 0.1 µm^2^ was counted in each ROI; in addition to discrete puncta, whole granules were counted as puncta.

### Co-localization analysis

To quantify co-localization of MON-2::mNG with mSc3::GOLG-4 (*ot1509*) or CTNS-1::mSc (*syb5270*) in ALM, 2-3 slices from Airyscan image stacks were chosen where both the soma and the perinuclear clusters of MON-2::mNG were clearly visible. The soma was outlined as ROI based on the GFP::PH domain. In Fiji ImageJ, Coloc2 was run to determine Pearson coefficient, which was averaged from 2-3 slices for each ALM. To quantify colocalization in the surrounding epidermis, a box with the dimensions of 25.5 x 15.3 µm was drawn below the soma of ALM as ROI in the same slices. Pearson coefficient calculated by Coloc2 was averaged from 3 slices for co-localization in epidermis for each animal. Attempts to analyze colocalization of PAD-1 or TAT-5 with MON-2 were unsuccessful due to rapid photobleaching of MON-2::mSc.

### Fluorescence Recovery After Photobleaching (FRAP)

FRAP on MON-2::mSG was performed using a Zeiss LSM900 microscope in confocal mode. Three rectangular ROIs were selected in the head region of each animal: one internal region for bleaching, one unbleached internal control, and one external region used as a control for subtracting background. Animals were bleached with 10 iterations of 100% 488 nm laser power. After bleaching, recovery was monitored every 30 s for 4 min. Normalized fluorescence intensity after bleaching was calculated as percentage of the unbleached ROI intensity.

### Imaging and quantitation of neuronal TSP-6::mSc-labelled extracellular vesicles

To image neuronal EV release we used TSP-6::mScarlet (*syb4122*), as described (Park et al., 2024). Animals were immobilized with 10 mM levamisole in M9 buffer and mounted on a 4% agarose pad for ∼1 h to achieve complete paralysis and collect EVs. Animals of multiple genotypes were mounted on the same slide to reduce variation due to imaging conditions. Confocal fluorescence images were acquired in a z-stack with a 63x objective lens on a Zeiss LSM800 confocal microscope. Maximum intensity projections were performed using Fiji. For quantitation of environmentally released EVs, we manually counted puncta labelled with TSP-6::mSc in a 67.25 µm (x) x 39.91 µm (y) x 12-17 µm (z) z-stack adjacent to the mouth. For quantitation of TSP-6::mSc puncta in the soma of AMsh cells labelled with CFP, we manually counted red puncta found in the soma in the images in a z-stack.

### Imaging and quantitation of embryonic extracellular vesicles

Each image of live 3- to 15-cell embryos expressing the PH::CTPD marker (Beer et al., 2019) was acquired with a projection of 2 z slices (0.3-0.5 µm apart) using Slidebook6 (3i). Individual EV puncta between the cell surface and eggshell were counted from images in an automated way as described (Guerra et al., 2026). Briefly, TIF images were analyzed using cmeAnalysis (Aguet et al., 2013) to detect fluorescent puncta within an editable region of interest (cell mask). Using custom MATLAB scripts available on GitHub, the position and Signal-to-Noise Ratio (SNR) were analyzed for each cmeAnalysis detection. Clusters or patches of EVs were counted as 1-2 puncta depending on size and any puncta between cells were not counted, likely undercounting the number of released EVs. To determine the effect of *mon-2* knockdown on embryonic EVs, L4 worms were fed with HT115 bacteria RNAi targeting *mon-2* and their embryos were analyzed for EV release.

### Duramycin staining and quantitation

Duramycin staining of dissected sperm was essentially as described (Maniates et al., 2025). Two stock solutions were prepared in advance: 5X sperm media containing 0.5 M HEPES (free acid, light sensitive), 1 M KCl, 5 M NaCl, 1 M CaCl_2_, 1 M MgSO_4_, 5 N NaOH, and dH_2_O in dark and 50 mM dextrose (5X stock). 1-2 days before staining, L4 males were transferred to a fresh plate. On the day of staining and imaging, a working solution was made to contain final concentrations of 1X sperm media and 10 mM Dextrose. A staining solution was made by mixing the working solution and dyes: the final concentrations of 0.5X Alexa488 Annexin V (ThermoFisher), 1.5 μg/mL Alexa594 Streptavidin (ThermoFisher), and 0.1 µM biotinylated Duramycin) (Molecular Targeting Technologies). 10-20 virgin adult males were scooped into a watch glass with a thin layer of M9 and stir with pick to rinse off bacteria. Males were scooped to 10-20 µL spot of the working solution in the center of a 4-well slide and dissected with 18– to 25-gauge needles by cutting at posterior third of worm to release a cloud of sperm. Staining solution was added to the spot, and the slide was incubated for 30 min in dark and imaged using a 63x/NA1.4 Plan-Apochromat objective lens of Zeiss Axio Observer.Z1 microscope. To quantitate staining, sperm cells were outlined using a segmented line tool and measured for fluorescence intensity in Fiji.

### Sequence alignment and AlphaFold

MON2 protein sequences of yeast (P48563), *C. elegans* (Q19338), *Drosophila* (Q9VLT1), Mouse (Q80TL7), and Human (Q7Z3U7) were imported from UniProt, aligned on Clustal Omega, and visualized in MView for the analysis of consensus residues. For visualization of the predicted structure of C. elegans MON-2, the PDB file provided on AlphaFold was imported into PyMOL. As PyMOL and AlphaFold use different approaches for secondary structures, some residues’ secondary structures were manually edited using “alter” command in PyMOL to match the AlphaFold structure (AF-Q19338-2-F1).

### Protein analysis using western blot

Worms were grown on NGM plates seeded with OP50 E. coli bacteria. Once confluent, worms were harvested with M9 and washed three times with M9. After the final wash, as much M9 supernatant as possible was removed, leaving the worm pellet with minimal M9. cOmplete proteinase inhibitor cocktail (Roche) was added to the pellet and then worm pellets were made into pop corns using liquid nitrogen. These popcorns were either cryomilled or manually ground using mortar and pestle. After grindates were obtained, they were dissolved in lysis buffer containing (50mM Tris buffer (pH7.5), 150mM NaCl, 10% glycerol, 0.1% NP-40 (lower concentrations can be used or none), HALT protease inhibitor (1X), HALT phosphatase inhibitor (1X), PMSF 1mM). Dissolved grindates were centrifuged at 15,000 RPM to obtain supernatant containing soluble proteins. Protein concentrations in the supernatant were measured, and appropriate amounts of proteins were mixed with 4X NuPAGE sample buffer and 10X NuPAGE reducing agent (Invitrogen), followed by heating at 95°C for 5 mins. Supernatants were loaded into NuPAGE tris-acetate gels, followed by standard gel electrophoresis, wet membrane transfer, and antibody incubation.

### Electron microscopy

Samples were subjected to high pressure freezing on a Leica EM ICE in OP50 concentrated in goat serum, freeze substitution into resin on a Leica EM AFS2 by the TAMU Microscopy and Imaging Center, and sectioning into 100-120 nm thick sections by the TAMU Image Analysis Lab for imaging on a 100kV FEI transmission electron microscope.

### Statistical analysis

Statistical analyses were performed using GraphPad Prism 10. Data were tested for normality, and parametric or non-parametric tests used as appropriate. Statistical significance was determined using Fisher’s exact test, unpaired t test or Mann-Whitney test. For multiple comparisons we used one-way ANOVA or Kruskal-Wallis tests followed by a post test. Data are represented as mean ± SEM unless noted. Sample sizes are shown inside or above columns in Figures or legends.

## Data availability

Strains and plasmids are available upon request. The authors affirm that all data necessary for confirming the conclusions of the article are present within the article, figures, and tables.

## Acknowledgements

We thank members of the Wehman, Jin, and Chisholm labs for valuable input throughout the work. We thank Vivian Cai, Ziyi Wang, and Dr. Huilin Zhou (UCSD) for their help on cryomilling worm samples. We also thank the Texas A&M University Microscopy and Imaging Center for TEM work (Research Resource ID: RRID: SCR_022128) and acknowledge the assistance of the Texas A&M University Image Analysis Laboratory, Texas A&M Veterinary Medicine & Biomedical Sciences (RRID: SCR_022479). Some strains were provided by the CGC, which is funded by NIH (P40 OD010440).

---

**Figure S1.**
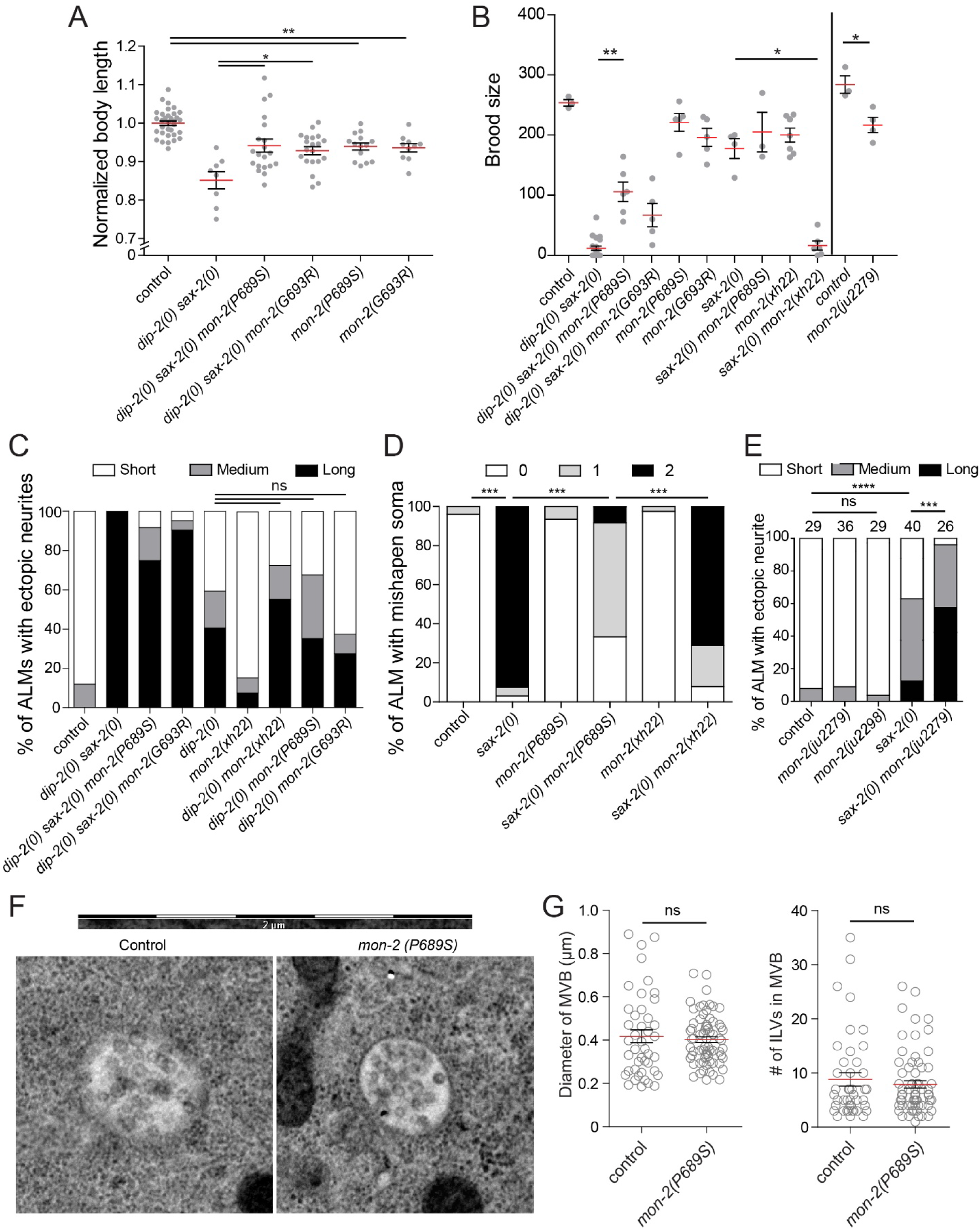
*mon-2* and *dip-2* do not genetically interact. (A) Quantitation of body length. Each dot represents a single 1-day old adult. \**p*<0.05, \*\**p*<0.01. Kruskal-Wallis and Dunn’s post hoc test. (B) Quantitation of brood size. Each dot represents the brood size of an animal. \**p*<0.05, \*\**p*<0.01. t-test and Kruskal-Wallis followed by Dunn’s post hoc test. (C) Quantitation of ectopic neurite defects of ALMs in 1-day old adults with combinations of *dip-2* and *mon-2* mutants. N=30. ns, not significant. (D) Quantitation of misshapen soma shape of ALMs in 1-day old adults. The defects were categorized based on severity, with scores of 0, 1, and 2 representing none, mild, and severe defects, respectively. (E) Quantitation of ALMs with ectopic neurites in 1-day old adults. Numbers above bars indicate sample size. \*\*\**p*<0.001. Fisher’s exact test on long neurite defects. (F) Ultrastructure of Multivesicular bodies in control and *mon-2(P689S)* mutant embryos. Scale, 2 µm. (G) Analysis of multivesicular body (MVB) in EM images shown in (F). *Left,* quantitation of the size of MVBs. *Right,* quantitation of intraluminal vesicles (ILVs) within MVBs. Mann-Whitney test: ns (non-significant).

**Figure S2.**
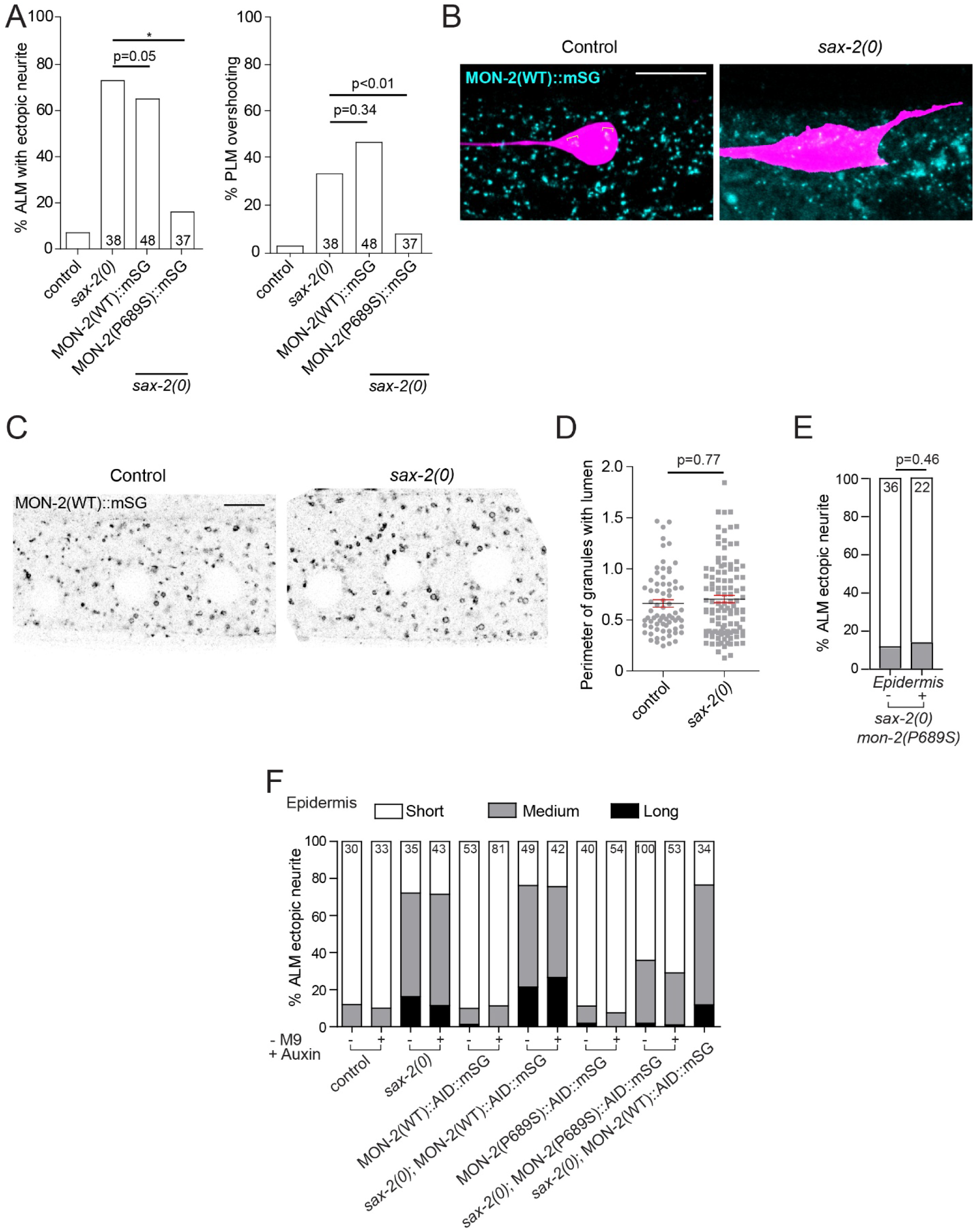
Function, expression, and depletion effect of endogenously tagged MON-2::mSG. (A) Quantitation of ALMs with ectopic neurites (*left*) and PLMs with overshooting axons (*right*) in 1-day old adults expressing variants of MON-2::mSG in *sax-2* mutant backgrounds. \**p*<0.05, \*\**p*<0.01. Fisher’s exact test. (B) Airyscan images of ALM neurons labelled with mRFP (magenta) expressing MON-2::mSG in wild-type and *sax-2* mutant backgrounds. Two yellow brackets indicate the regions concentrated with MON-2::mSG on each side of the nucleus. Scale = 10 µm. (C) Airyscan images of oocytes expressing MON-2::mSG in wild-type and *sax-2* mutant backgrounds. Scale = 10 µm. (D) Quantitation of the perimeter of granules labelled with MON-2::mSG in oocytes. Each data point indicates the perimeter of each granule measured. Mann-Whitney test. (E) Quantitation of ALM ectopic neurite defects in *sax-2(0) mon-2(P689S)* overexpressing *mon-2*(+) cDNA under the control of an epidermal promoter *Pcol-10 (juEx8604)*. – and + indicate the absence and presence of extrachromosomal array. Numbers inside bars indicate the number of animals scored. Fisher’s exact test. (F) Quantitation of ALM ectopic neurite defects in *sax-2(0)* with chronic depletion of *mon-2* in an epidermal specific manner under auxin treatment. Numbers inside bars indicate the number of 1-day old adults scored. Fisher’s exact test.

**Figure S3.**
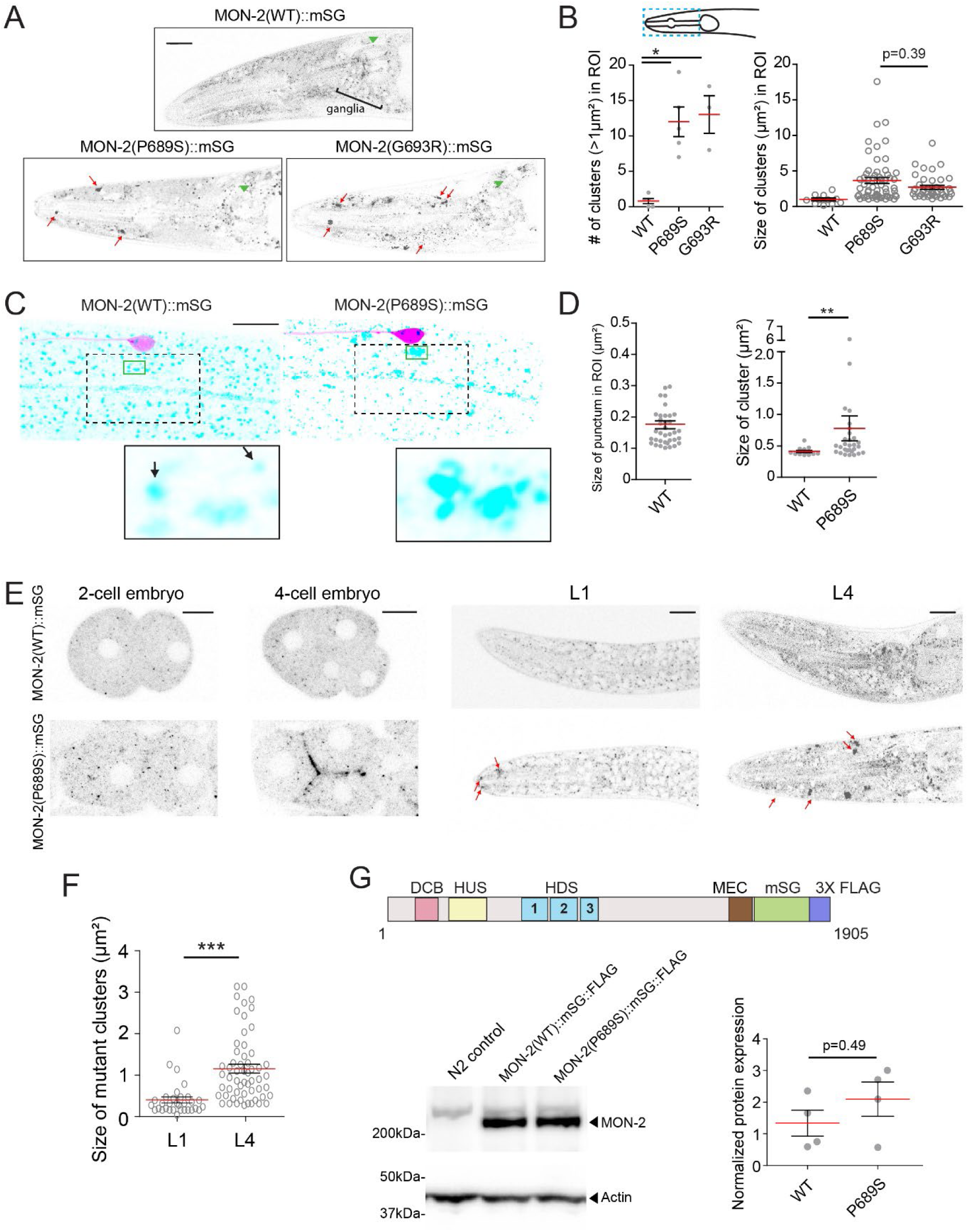
Effects of gain-of-function mutation on MON-2 localization at various life stages. (A) Head regions in 1-day old adults expressing variants of MON-2::mSG. Gain-of-function (*gf*) mutants of MON-2 exhibit clustering. Green triangles and red arrows indicate posterior pharyngeal bulb and the clustering of MON-2, respectively. Scale = 10 µm. (B) Quantitation of MON-2 clustering in a head region. *Top*, the schematic diagram of a head region with ROI drawn in a blue dashed box. *Bottom left*, the number of clusters defined as any mSG signal with the area of >1 µm^2^ was measured in ROI. Each data point represents the value measured in each animal. \**p*<0.05. Kruskal-Wallis and Dunn’s post hoc test. *Bottom right*, Quantitation of the area of each cluster. (C) Airyscan images of WT or *gf* mutant MON-2::mSG (cyan) expressed in ALMs labelled with mRFP (magenta) and the surrounding epidermis. Black dotted boxes indicate region of interest (ROI) for measuring the average size of puncta and clusters. Green boxes indicate regions magnified in bottom images in which different sizes of puncta are pointed by black arrows. Scale, 10 µm. (D) Quantitation of puncta and cluster sizes. Error bars in the left and right graphs represent SD and SEM, respectively. \*\**p*<0.01. Mann-Whitney test. (E) Single-slice images of 2-cell and 4-cell embryos and heads expressing MON-2(WT)::mSG and MON-2(P689S)::mSG at L1 and L4 larval stages. Red arrows point to MON-2(P689S)::mSG clusters. Scales = 10 µm. (F) Quantitation of MON-2(P689S)::mSG cluster sizes at L1 and L4 larval stages. \*\*\**p*<0.001. Mann-Whitney test. (G) *Top,* MON-2 protein structure with defined domains, mSG, and 3X FLAG tag. The fusion protein is composed of 1905 amino acids. *Bottom left,* western blot images displaying MON-2 and actin bands. *Bottom right,* quantification of MON-2 protein levels normalized to actin protein levels. Three data points in each genotype represent three independent biological samples. Mann-Whitney test.

**Figure S4.**
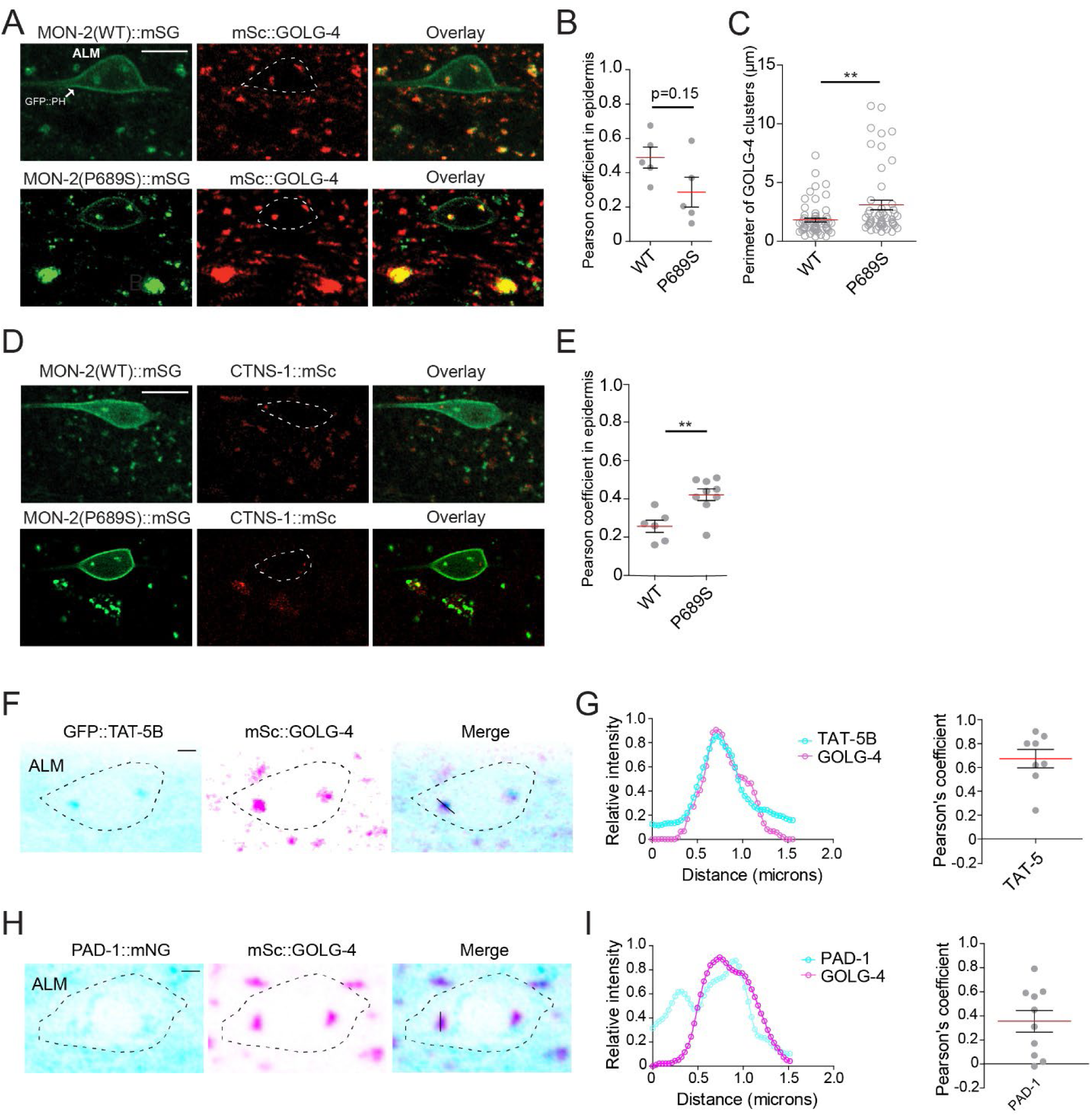
Neuronal and epidermal localization of MON-2 and related proteins. (A) Airyscan images of MON-2::mSG and the Golgi marker mSc::GOLG-4 in ALMs and the surrounding epidermis. The membrane marker (GFP-PH domain) labels ALMs whose somas are outlined with white dashed lines. Clustering of MON-2(P689S)::mSG is associated with that of mSc::GOLG-4 in epidermis. Scale, 10 µm. (B) Quantitation of co-localization between MON-2::mSG and mSc::GOLG-4 in epidermis. Pearson coefficient was calculated to determine co-localization. ROI is a region immediately below the ALM soma. Each dot indicates the degree of co-localization in a single 1-day old adult. (C) Quantitation of the perimeter of GOLG-4 clusters in epidermis. \*\**p*<0.01, Mann-Whitney test. (D) Airyscan images of ALMs labelled with the membrane marker (GFP-PH domain) and the surrounding epidermis. Wild-type and *gf* mutant MON-2 mSG are expressed with a lysosomal marker, CTNS-1::mSc. In epidermis, clustering of mutant MON-2 is associated with that of CTNS-1::mSc. Scale, 10 µm. (E) Quantitation of co-localization between MON-2::mSG and CTNS-1::mSc in epidermis. Pearson coefficient was calculated to determine co-localization. ROI is a region immediately below the ALM soma. Each data point represents Pearson’s coefficient from an individual 1-day old adult. \*\**p*<0.01, Mann-Whitney test. (F) Airyscan images of endogenous TAT-5B tagged with GFP (cyan) and the Golgi marker GOLG-4 tagged with mSc (magenta) in ALM soma. Black dotted lines outline the ALM soma. (G) *Left,* line scan of the GFP::TAT-5 and the Golgi marker mSc::GOLG-4 signals along the black line across the GOLG-4 puncta shown in the Merge image in (F). *Right*, Quantitation of co-localization between GFP::TAT-5B and mSc::GOLG-4 in the ALM soma. (H) Airyscan images of endogenous PAD-1 tagged with mNeonGreen (mNG) (cyan) and mSc::GOLG-4 (magenta) in ALM soma. Black dotted lines outline the ALM soma. (I) *Left*, line scan of PAD-1::mNG and mSc::GOLG-4 signals along the black line across the Golgi puncta shown in the Merge image in (H). *Right*, quantitation of co-localization between mSc::GOLG-4 and PAD-1::mNG puncta overlapping with mSc::GOLG-4 in the ALM soma.

**Figure S5.**
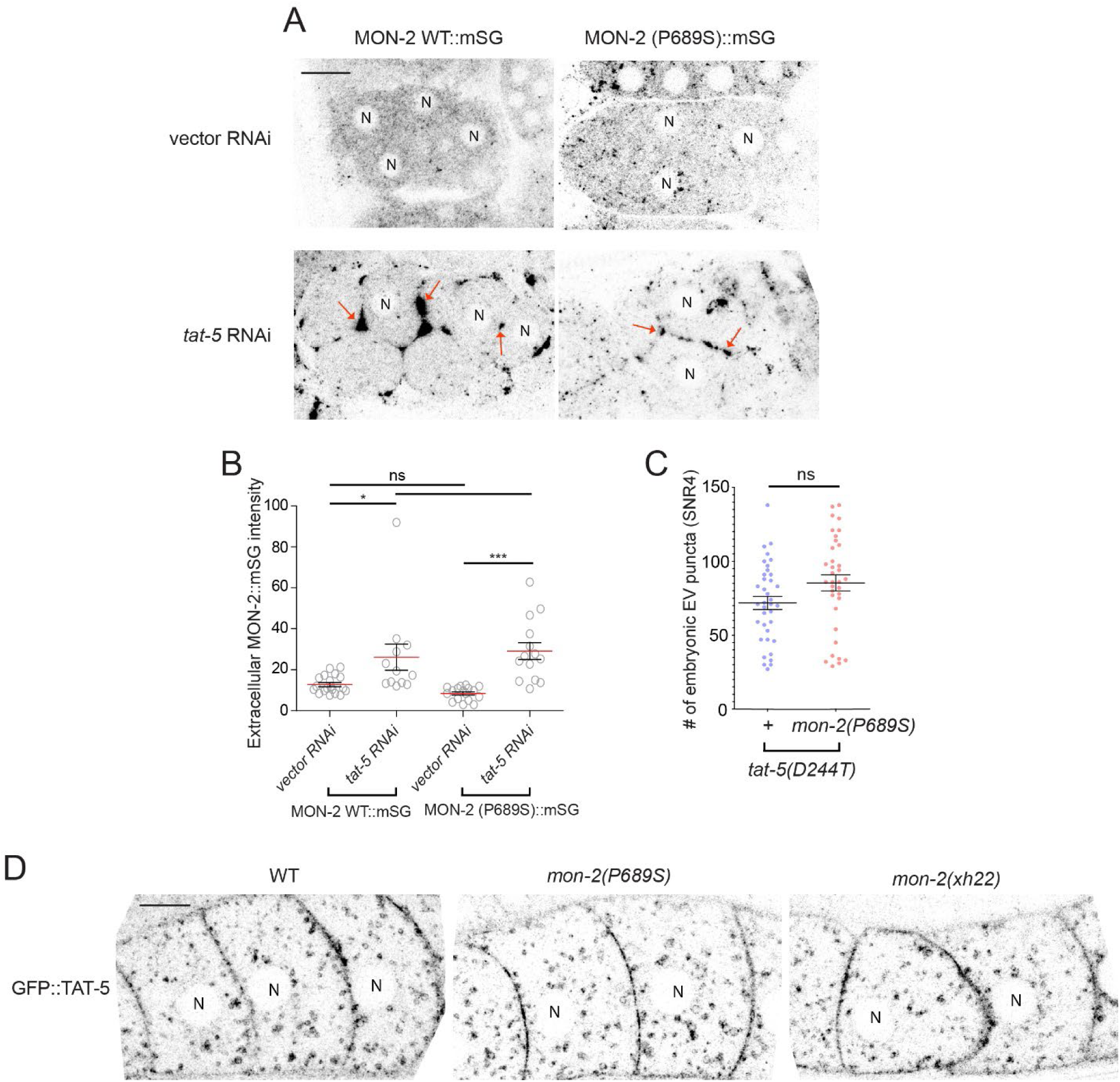
The effect of MON-2 (P689S) on elevated EV release in embryos with *tat-5* knockdown. (A) Confocal (LSM900) images of embryos expressing WT or P689S mutant form of MON-2::mSG from parents grown on bacteria expressing empty-vector RNAi or *tat-5* knockdown. N indicates nucleus. Red arrows indicate released EVs labelled with MON-2::mSG. Scale = 10 µm. (B) Quantitation of MON-2::mSG in the extracellular space or the plasma membrane. \**p*<0.05 and \*\*\**p*<0.001, Kruskal-Wallis and Dunn’s post hoc test. (C) Quantitation of embryonic EVs detected as fluorescent puncta captured between the cell surface and eggshell. t-test: ns (non-significant). (D) Airyscan images of oocytes expressing endogenous TAT-5B tagged with GFP (GFP::TAT-5B KI) in WT and *mon-2* mutant backgrounds. N indicates nucleus. Scale = 10 µm.

